# iCow enables an atlas of genome-scale metabolic models across bovine tissues and cell types

**DOI:** 10.64898/2026.12.15.774350

**Authors:** Omar Keshk, Evangelia Vayena, Maria Masid, Kazuma Miyai, Vassily Hatzimanikatis

## Abstract

Improving nutrient use in cattle requires understanding the metabolic capabilities of individual tissues. Here, we present iCow, a curated genome-scale reconstruction of *Bos taurus* metabolism that integrates genomic evidence with mammalian biochemical knowledge. We refined the reconstruction to support essential cellular functions and integrated it with transcriptomic data to generate an atlas of 60 tissue and cell models. These models preserve their assigned functions and share a core of metabolic genes, while differing in retained pathway content across tissue contexts. Together, iCow and its atlas provide a framework for investigating tissue-associated metabolic dependencies and developing testable hypotheses about how nutrient availability and genetic perturbations could affect bovine metabolism.

## Introduction

The dairy and beef industries rest on a long history of cattle husbandry that began with domestication approximately 10,000 years ago^1^. Their continuing importance reflects the ability of cattle to convert fibrous feed into milk and meat through the combined metabolism of rumen microorganisms and host tissues^2^. Global demand for dairy products is projected to increase over the coming decade, placing further emphasis on efficient production with lower environmental impacts^3^. Yet the biochemical mechanisms linking nutrition, production and physiological adaptation remain incompletely understood^4,5^. Understanding these mechanisms is particularly important in the dairy cow, which must sustain milk production while maintaining its own physiological functions^4^.

During lactation, homeostatic mechanisms preserve physiological equilibrium while homeorhetic regulation coordinates the changes in tissue metabolism needed to support milk synthesis^4^. These changes influence how absorbed nutrients are distributed among competing metabolic uses. For example, the efficiency of nitrogen transfer into milk protein depends on how absorbed amino acids are used by the gut, liver and peripheral tissues, and varies with amino acid and energy supply^6^. Much of the cow’s energy is supplied by volatile fatty acids produced during ruminal fermentation^2^. Their subsequent processing by the gut and liver shapes the substrates available to other tissues; propionate, in particular, provides a major precursor for hepatic glucose synthesis and thereby contributes to the glucose needed for lactose production^7,8^. Understanding responses to changes in nutrient supply therefore requires characterizing both the metabolic capabilities of individual tissues and the connections through which they influence nutrient use across the animal. Nutritional interventions illustrate the value of examining these connections. In pregnant, nonlactating cows subjected to feed restriction supplying 41% of the net-energy requirements for maintenance and pregnancy, rumen-protected choline reduced hepatic triacylglycerol accumulation and increased hepatic secretion of triacylglycerol-rich lipoproteins^9^. These findings implicate hepatic lipid export in the response to choline and connect an observed benefit to a specific metabolic process. Such interventions illustrate the need for mechanistic frameworks that connect nutrient supply with specific metabolic processes.

Genome-scale metabolic models (GEMs) provide a framework for this type of investigation. Built from genomic annotations and biochemical evidence, they organize metabolic and transport reactions into compartmentalized networks linked to genes where associations are supported^10^. Flux balance analysis (FBA) uses this representation to evaluate feasible metabolic fluxes under steady-state, nutrient and reaction constraints, often relative to a specified objective^11^. Thermodynamics-based flux analysis (TFA) can further constrain these possibilities using reaction Gibbs energies and metabolite concentrations^12^. The same reaction network acts as a scaffold for integrating transcriptomic, proteomic and metabolomic data, which can inform context-specific models and their constraints^10,13^. Nutritional and genetic perturbations can then be explored in silico to prioritize hypotheses for experimental testing^10,11^. In cattle, the BtaSBML2986 reconstruction has already supported models of cultured muscle cells and comparisons with experimental measurements^14^. Extending this approach across bovine tissues would enable their metabolic capabilities to be examined within a common biochemical framework and provide a foundation for future models of inter-tissue nutrient exchange.

Here, we present iCow, a curated genome-scale reconstruction of Bos taurus metabolism, together with an atlas of 60 expression-informed tissue and cell-context models. We combined homology-based reconstruction with complementary functional annotation and refined the resulting network through structural checks and metabolic-task-guided curation. Integration with CattleGTEx transcriptomic data from CattleGTEx^15^ generated context-specific models that preserve their assigned metabolic functions. Analysis of their gene and reaction content revealed a shared metabolic gene core alongside tissue-associated differences in pathway retention. We also developed iCow.ch from a Brown Swiss genome assembly and compared its reaction content with iCow to assess the consistency of metabolic reconstruction across bovine genomes. Together, these reconstructions provide a resource for examining bovine metabolism in silico and developing testable hypotheses about nutrient use.

## Results

### Complementary evidence expands the biochemical coverage of iCow

To reconstruct bovine metabolism, we first drew on the biochemical knowledge already assembled in the human reconstruction Recon3D^16^ (Fig. 1). Using reciprocal bovine-human protein homology, we generated an initial draft containing 5,457 reactions and 4,486 compartment-specific metabolite entries. We then annotated bovine proteins against KEGG to identify additional reactions that were not recovered through homology^17^. This added 2,509 reactions, increasing the draft to 7,966 reactions. Comparison with a complementary bovine reconstruction informed by cattle-human orthology and macrophage transcriptomic data identified a further 260 reactions, which we also incorporated into the draft (Methods).

**Fig. 1.**
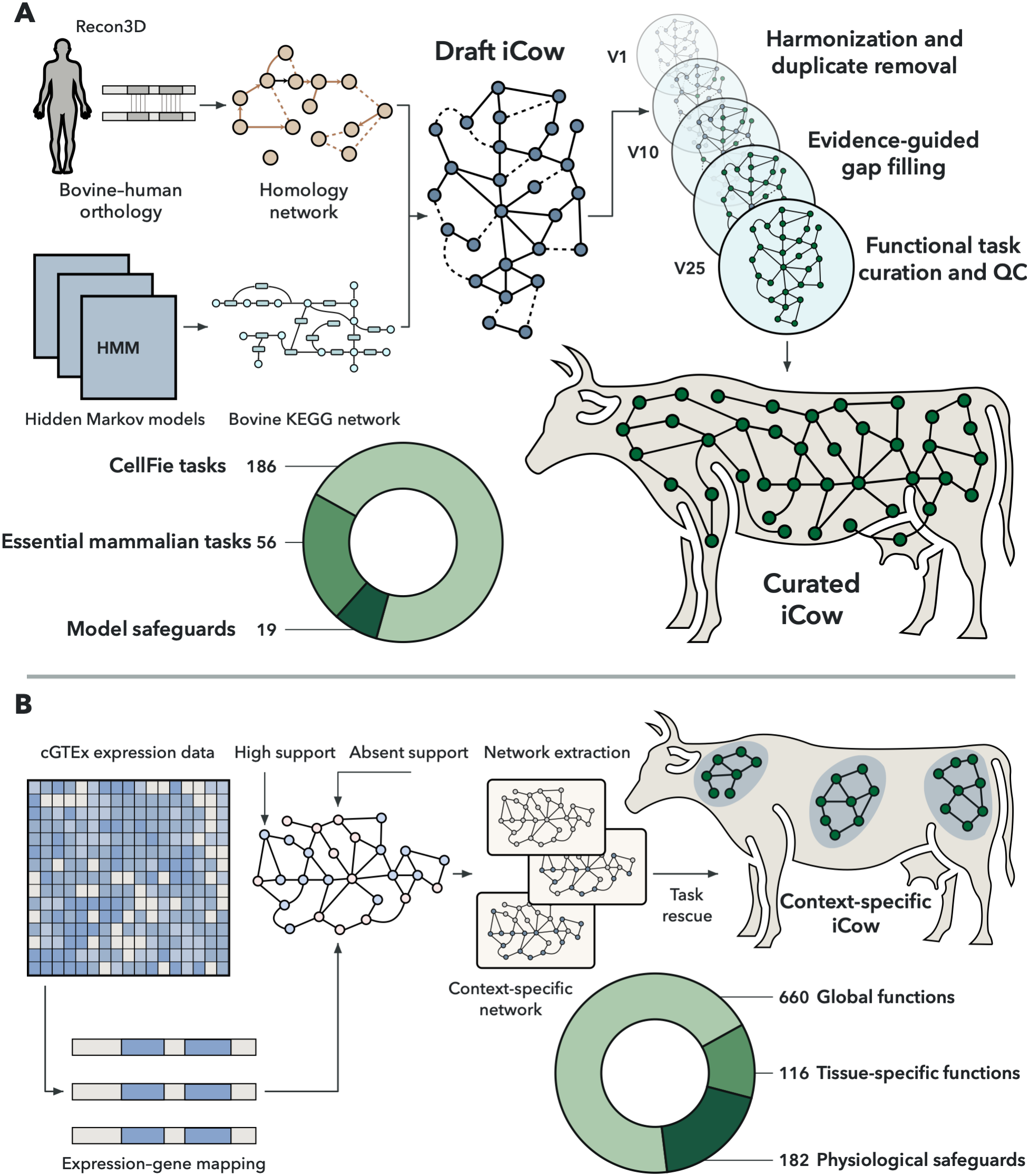
Reconstruction and tissue contextualization of iCow. Overview of the computational workflow used to reconstruct the bovine genome-scale metabolic model iCow and derive 60 tissue and cell-context models. **A.** The draft combined Recon3D reactions supported by reciprocal bovine–human protein matches with KEGG reactions assigned to *Bos taurus* proteins using hidden Markov models (HMMs). Curation from V1 to V25 included identifier harmonization, duplicate removal, evidence-guided gap filling and functional testing. All 56 essential mammalian tasks and 186 CellFie tasks were feasible. The 19 outcomes tested by model safeguards remained infeasible. **B.** Cattle Genotype-Tissue Expression (cGTEx) profiles were mapped to iCow genes to assess reaction support. Task-guided rescue restored required functions lost during network extraction. The three shaded networks illustrate separate context models. All 11 global tasks were feasible in each of the 60 tissue and cell-context models (660 model–task pairs). All 116 tissue-specific model–task pairs were feasible, and all 182 physiological safeguard checks passed.

These sources expanded the biochemical content of the draft, which we then curated to support the required metabolic functions. We added a biomass reaction and extended exchange and intracellular transport coverage to connect metabolism across compartments and to extracellular substrates. We then filled gaps in biomass-precursor synthesis and other required functions, removed duplicate and structurally inconsistent reactions, and corrected reaction bounds that permitted spurious conversions. The resulting model, iCowV25, contains 10,919 reactions, 7,432 compartment-specific metabolite entries and 2,655 gene identifiers (Fig. 2A and Supplementary Table 1).

**Fig. 2.**
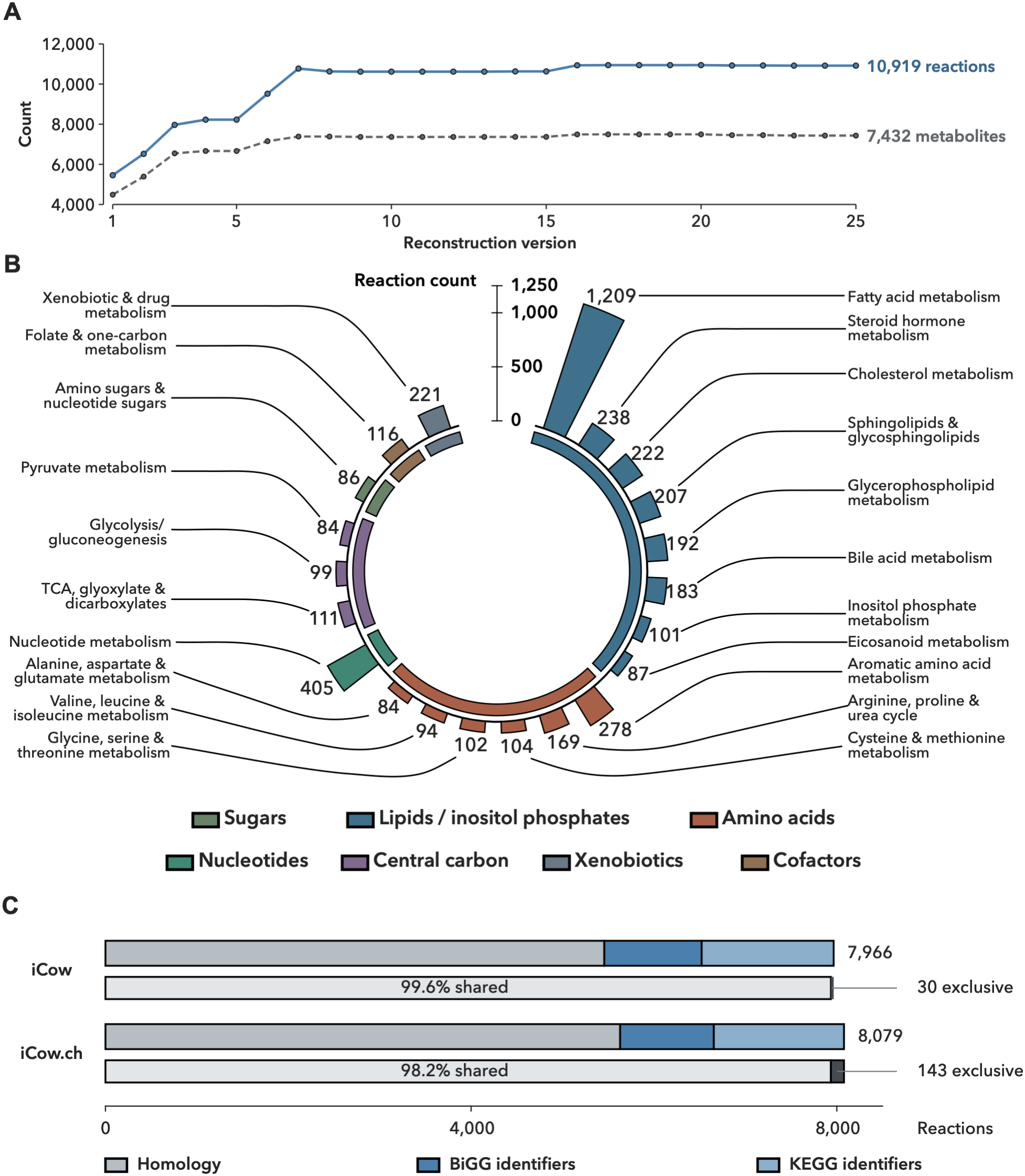
Reconstruction of iCow, metabolic composition and comparison with iCow.ch. **A.** Reaction and metabolite counts across 25 versions of iCow. The final model contains 10,919 reactions and 7,432 metabolites, counting a metabolite separately in each compartment where it occurs. **B.** The 21 largest metabolic families in the final model, including the two families tied for twentieth place. Related subsystem annotations were grouped into metabolic families, and each reaction was counted once per family. Reactions assigned to multiple families contribute to each. Bar lengths indicate reaction counts, and colours distinguish broader metabolic categories. **C.** Reaction content of iCow and the Brown Swiss reconstruction, iCow.ch, at the same draft stage (V3). For each draft, the upper bar shows reactions retained by homology and those added from KEGG with either BiGG or KEGG identifiers. Upper bars distinguish homology-derived reactions from KEGG-derived additions represented with BiGG or KEGG reaction identifiers. Lower bars distinguish shared and reconstruction-specific identifiers. The drafts share 7,936 identifiers, accounting for 99.6% of iCow and 98.2% of iCow.ch. Both drafts used Recon3D as their template, and iCow.ch reused the iCow reaction definitions and metabolite mappings for KEGG integration.

The curated model spans eight intracellular compartments and the extracellular space and includes pathways for central carbon, amino acid, nucleotide and lipid metabolism. To examine how these processes were represented, we grouped related subsystems into functional families. Fatty acid metabolism was the largest family, with 1,209 distinct reactions, while other large families included nucleotide, steroid hormone and cholesterol metabolism (Fig. 2B). Fatty acid oxidation was also the largest individual metabolic subsystem, with 817 reactions, most assigned to mitochondria, peroxisomes or the cytoplasm (Extended Data Fig. 1A).

We also examined whether the reconstruction approach recovered similar reaction content from another bovine genome assembly. We therefore repeated the homology-based and KEGG reconstruction stages using a Brown Swiss (Braunvieh) assembly, generating iCow.ch. At the matched V3 stage, iCow.ch contained 8,079 reactions, compared with 7,966 in iCowV3. The two drafts shared 7,936 reaction identifiers, representing 99.6% of iCowV3 and 98.2% of iCow.ch (Fig. 2C and Supplementary Table 1). The two assemblies yielded closely overlapping reaction content at the same reconstruction stage. The remaining differences are predominantly associated with the homology-derived content and require gene-level examination before they can be interpreted as biological differences.

### Task-guided curation enables required metabolic functions and blocks spurious conversions

To examine whether the reactions assembled in iCow could support expected metabolic functions, we used 56 essential mammalian tasks and 186 CellFie-derived tasks to guide curation^13,18^. These tasks tested functions such as ATP generation from glucose and heme biosynthesis under defined substrate conditions. We also applied 19 safeguards to detect spurious conversions, including ATP generation without an energy-providing substrate and carbon dioxide production without a carbon input. Together, these tests exposed missing biosynthetic steps and reaction bounds that either prevented required functions or allowed unsupported conversions.

We used these failures to identify the corrections needed in the network. For heme biosynthesis, these included adding a ferrochelatase reaction and reactivating the coproporphyrinogen oxidase reaction. Restricting reaction directionality also prevented spurious ATP generation (Extended Data Fig. 2 and Supplementary Tables 2 and 3). After curation, all 242 tasks representing expected metabolic capabilities were feasible (Fig. 3A), and all 19 safeguards remained blocked under their specified test conditions (Supplementary Table 4). The feasible tasks covered amino acid, lipid, carbohydrate, nucleotide, energy, vitamin and cofactor, and glycan metabolism, as well as biomass production.

**Fig. 3.**
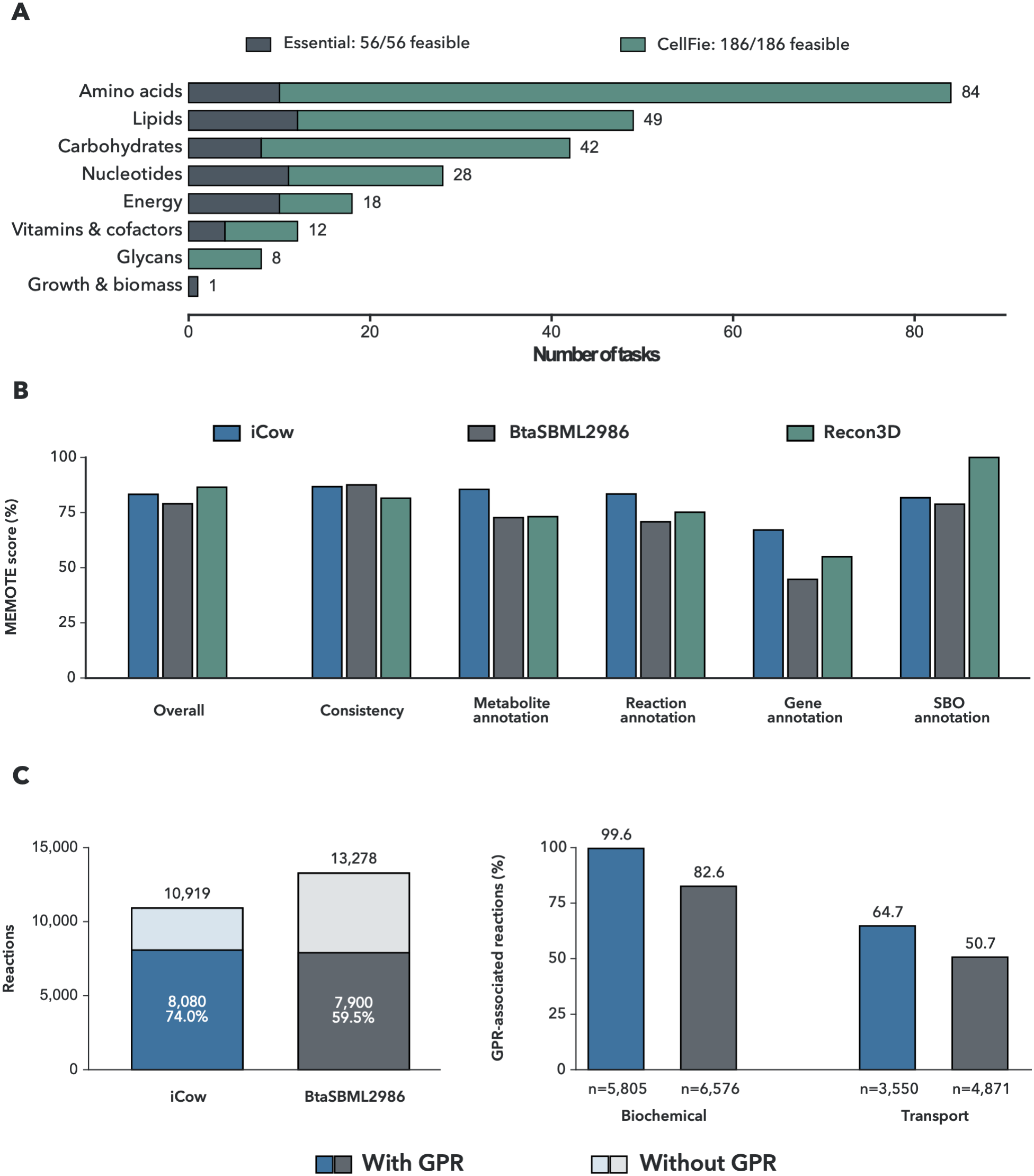
Functional assessment, annotation quality and gene-reaction associations in iCow. **A.** All 56 essential mammalian tasks and all 186 CellFie tasks were feasible in iCow under their specified test conditions. Bar segments show how many tasks from each library fall within each of eight metabolic domains. **B.** Overall MEMOTE scores and scores for model consistency and four annotation categories in iCow, BtaSBML2986 and Recon3D. Scores for iCow and Recon3D came from their MEMOTE reports. Scores for BtaSBML2986 were reported by its authors (Lee et al., 2024, Fig. 4B). SBO ( Systems Biology Ontology). The latter therefore provides a contextual benchmark rather than a comparison under matched testing conditions. **C.** Reactions with gene-protein-reaction (GPR) associations in the two bovine models. Across the whole model (left), 8,080 of 10,919 reactions in iCow (74.0%) and 7,900 of 13,278 in BtaSBML2986 (59.5%) had a GPR association. The bars on the right show the percentage of biochemical and transport reactions with a GPR association. Each *n* gives the total number of reactions in that class for that model. Boundary reactions contribute only to the whole-model totals.

Alongside these functional tests, we assessed model consistency and annotation using MEMOTE^19^. iCow obtained an overall score of 83.3%, compared with 86.5% for Recon3D. The authors of BtaSBML2986 reported an overall score of 79.0%^14^. Among the three models, iCow had the highest scores for metabolite, reaction, and gene annotation (Fig. 3B).

### iCow contains more gene-associated reactions than BtaSBML2986

After curation, iCow supported all 242 expected metabolic tasks (Fig. 3A), while all 19 verification safeguards remained blocked under their specified test conditions. We next compared its reaction content and gene associations with those of the bovine reconstruction BtaSBML2986^14^. iCow contains fewer reactions overall, with 10,919 compared with 13,278 in BtaSBML2986. However, more iCow reactions are linked to genes through gene-protein-reaction (GPR) associations: 8,080 (74.0%) compared with 7,900 (59.5%) in BtaSBML2986 (Fig. 3C).

To determine whether the higher GPR coverage also held within reaction classes, we classified reactions in both models as biochemical, transport or boundary using the same structural criteria. GPR associations covered 99.6% of biochemical reactions in iCow (5,782 of 5,805), compared with 82.6% in BtaSBML2986 (5,431 of 6,576). The proportion of transport reactions with a GPR association was also higher in iCow, at 64.7% compared with 50.7% in BtaSBML2986 (Fig. 3C).

We also examined how reactions were distributed across shared metabolic subsystem labels (Extended Data Fig. 1B). Reactions annotated as fatty acid oxidation accounted for 7.48% of all reactions in iCow and 3.94% in BtaSBML2986, whereas those annotated as drug metabolism accounted for 1.57% and 4.14%, respectively. These proportions reflect both reaction content and annotation conventions. For example, iCow groups fatty acid oxidation reactions under a broad label, whereas BtaSBML2986 distributes related reactions across labels specifying chain length, saturation state and compartment.

### Comparison of bovine and human central metabolism reveals shared pathways and distinct network features

Human homology provided the initial scaffold for iCow, which we subsequently expanded through bovine annotation and functional curation. We therefore compared the curated network with its human reference to examine their shared reaction content and identify the additional reactions represented in each reconstruction. We focused on central metabolism, where pathways connecting carbon utilization, nitrogen processing and energy generation provided a common set of processes for this comparison. Using redGEM, we reduced iCow and the thermodynamically curated Recon3D reference around the same selected pathways and their connecting reactions^20,21^. The resulting networks contained 719 and 903 reactions, respectively, and shared 547 reaction identifiers, accounting for 76.1% of the reduced iCow network (Fig. 4).

**Fig. 4.**
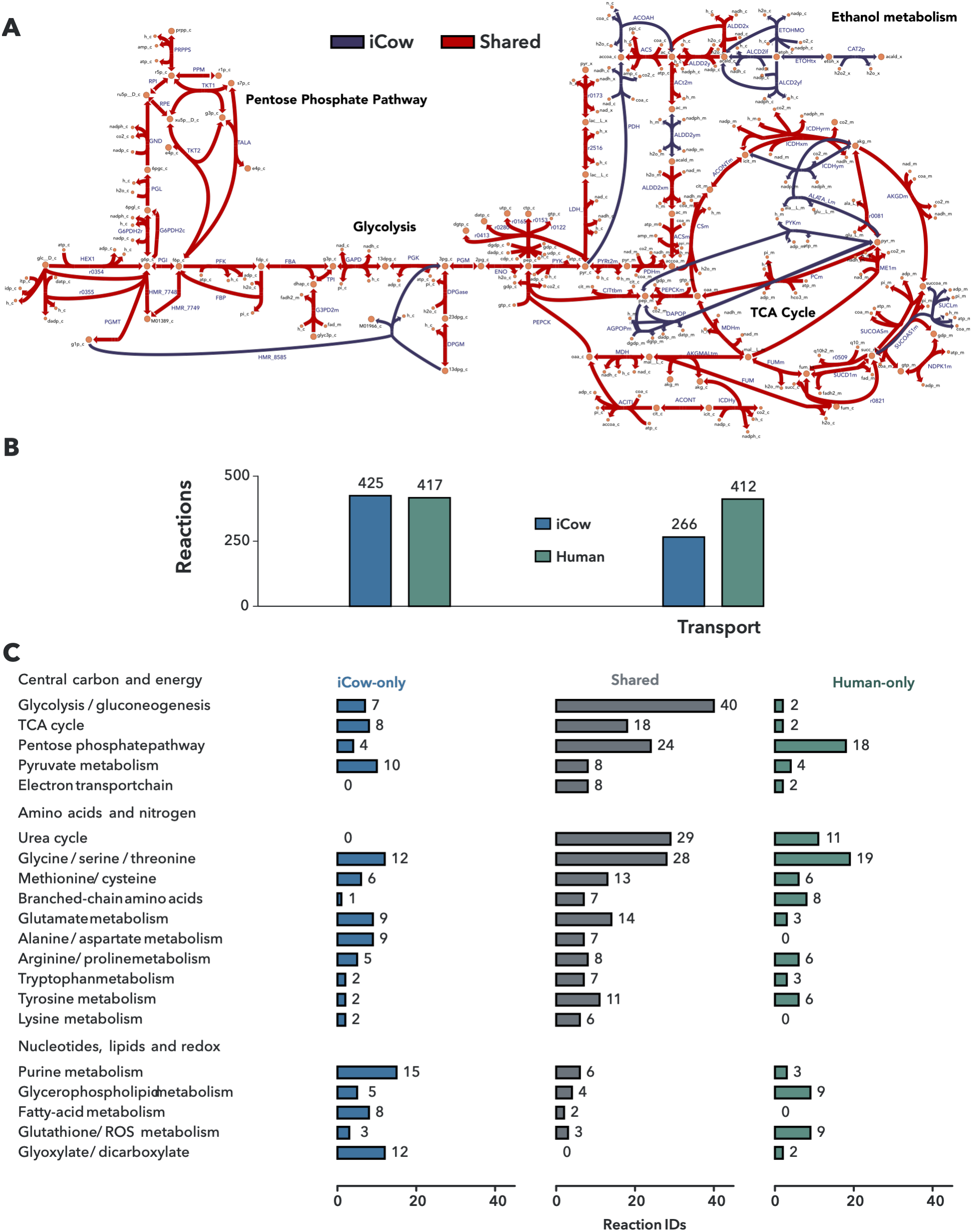
Shared and model-specific reactions in reduced bovine and human metabolic networks. Networks were extracted using redGEM from iCow and the thermodynamically curated Recon3D input distributed with redHUMAN, using the same selected central pathways and reduction settings. The reduced networks contained 719 and 903 reaction identifiers, respectively. Of these, 547 were shared, 172 occurred only in the iCow reduction and 356 occurred only in the human reduction. **A.** Escher map of central carbon metabolism in iCow, showing glycolysis, the pentose phosphate pathway, the tricarboxylic acid (TCA) cycle and their connections to ethanol metabolism. **B.** Biochemical and transport reaction counts in each reduction. Boundary reactions are excluded from this panel, so the bars do not sum to the complete network inventories. **C.** Reaction overlap within 20 pathway groups. For each pathway, the bars show the numbers of reaction identifiers found only in the iCow reduction, shared by both reductions or found only in the human reduction. Pathway assignments draw on annotations from both models. Each identifier is counted once per pathway and can contribute to more than one pathway.

To determine why the human reduction contained more reactions overall, we compared the reaction classes retained in each network. Biochemical reaction counts were similar, with 425 in iCow and 417 in the human model, whereas transport reactions numbered 266 and 412, respectively. The 146 additional transport reactions in the human reduction accounted for most of the difference in total network size (Fig. 4B). Within the biochemical reaction sets, 270 identifiers were shared, representing roughly two-thirds of the biochemical reactions in each network.

We next examined how this overlap was distributed across the pathways represented in both reductions (Fig. 4C and Supplementary Table 5). The two networks shared 40 reaction identifiers assigned to glycolysis and gluconeogenesis, and all 29 urea-cycle-associated identifiers retained in the iCow reduction were also present in the human reduction. Other pathways combined a shared reaction set with different numbers of additional entries. The pentose phosphate pathway contained 24 shared identifiers, together with 18 found only in the human reduction and four found only in iCow. Pyruvate metabolism showed the opposite balance: eight identifiers were shared, whereas ten occurred only in the iCow reduction and four only in the human reduction.

### Transcriptomic integration produces a function-preserving atlas of 60 bovine tissue models

To extend iCow to individual tissues and cell types, we integrated the reconstruction with transcriptomic data from the cattle Genotype-Tissue Expression compendium^15^. After sample quality control and tissue-level screening, expression data supported model construction for 62 contexts (Extended Data Fig. 3 and Supplementary Table 6). For each context, we used iCow’s gene-protein-reaction associations to translate gene expression into reaction-level support. This evidence guided reaction selection, while shared and tissue-specific metabolic tasks defined the functions that each model had to retain (Supplementary Table 7). We combined these inputs in a custom task-constrained extraction workflow inspired by Maurizio et al. (2024)^22^, restoring supporting reactions from iCow when extraction disrupted an assigned function (Supplementary Table 8). Models entered the atlas only when all assigned functions were feasible and all applicable safeguards remained blocked (Methods).

Sixty tissue and cell models met these requirements and formed the final atlas. Each model supported the shared energy and biosynthetic tasks, together with the additional functions assigned to its tissue or cell context. These included gluconeogenesis and ureagenesis in liver, ammoniagenesis in kidney and butyrate-derived ketogenesis in ruminal tissues. Requirements in other contexts covered substrate utilization, lipid metabolism and hormone synthesis. All applicable safeguards also remained blocked, including those testing for host methane production and extrahepatic cholate secretion. Across the shared, tissue-assigned and safeguard panels, the atlas reproduced all 958 expected model-task outcomes (Extended Data Fig. 4 and Supplementary Table 7).

These functions were supported by networks of different sizes. The fraction of iCow reactions retained ranged from 62.7% in the oocyte model to 77.4% in the uterine caruncle model (Fig. 5). Kidney and small intestine followed uterine caruncle in reaction count, while muscle and macrophage were the next smallest models after oocyte. Every model retained a larger fraction of iCow metabolites and genes than of its reactions. Metabolite retention ranged from 74.9% to 88.0% across the atlas, while gene retention ranged from 77.3% in the oocyte model to 94.0% in the kidney model.

**Fig. 5.**
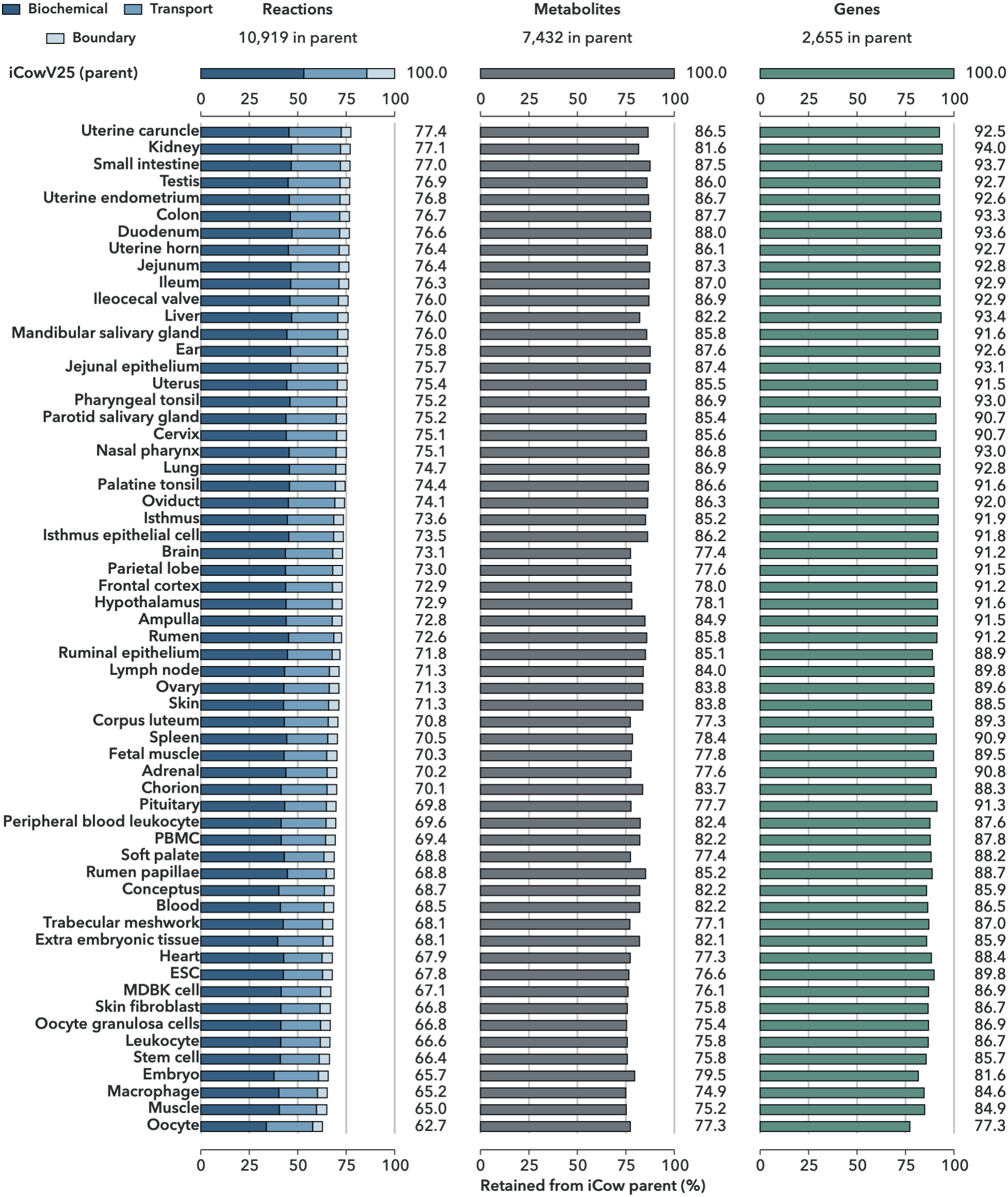
Reaction, metabolite and gene retention across 60 bovine tissue and cell models. Each row shows the percentage of iCow reactions, metabolites and genes retained in one model. Models are ordered by decreasing reaction count. The parent model, shown at 100%, contains 10,919 reactions, 7,432 compartment-specific metabolite entries and 2,655 genes. The stacked reaction bars distinguish biochemical, transport and boundary reactions. Each segment is expressed as a percentage of all 10,919 parent reactions. Labels report total retention percentages. Across the atlas, the models retained 62.7-77.4% of reactions, 74.9-88.0% of metabolites and 77.3-94.0% of genes.

### Bovine tissue models share a metabolic gene core but differ in pathway retention

Although the tissue and cell models differed in size, they shared a common set of metabolic genes. Of the 2,620 model gene identifiers represented across the atlas, 1,755 (67.0%) were retained in all 60 models (Fig. 6A and Supplementary Table 9). Gene sharing extended beyond this core: nearly three-quarters of the remaining genes occurred in more than half of the models, including 243 that were absent from just one. Only nine genes were confined to a single model.

**Fig. 6.**
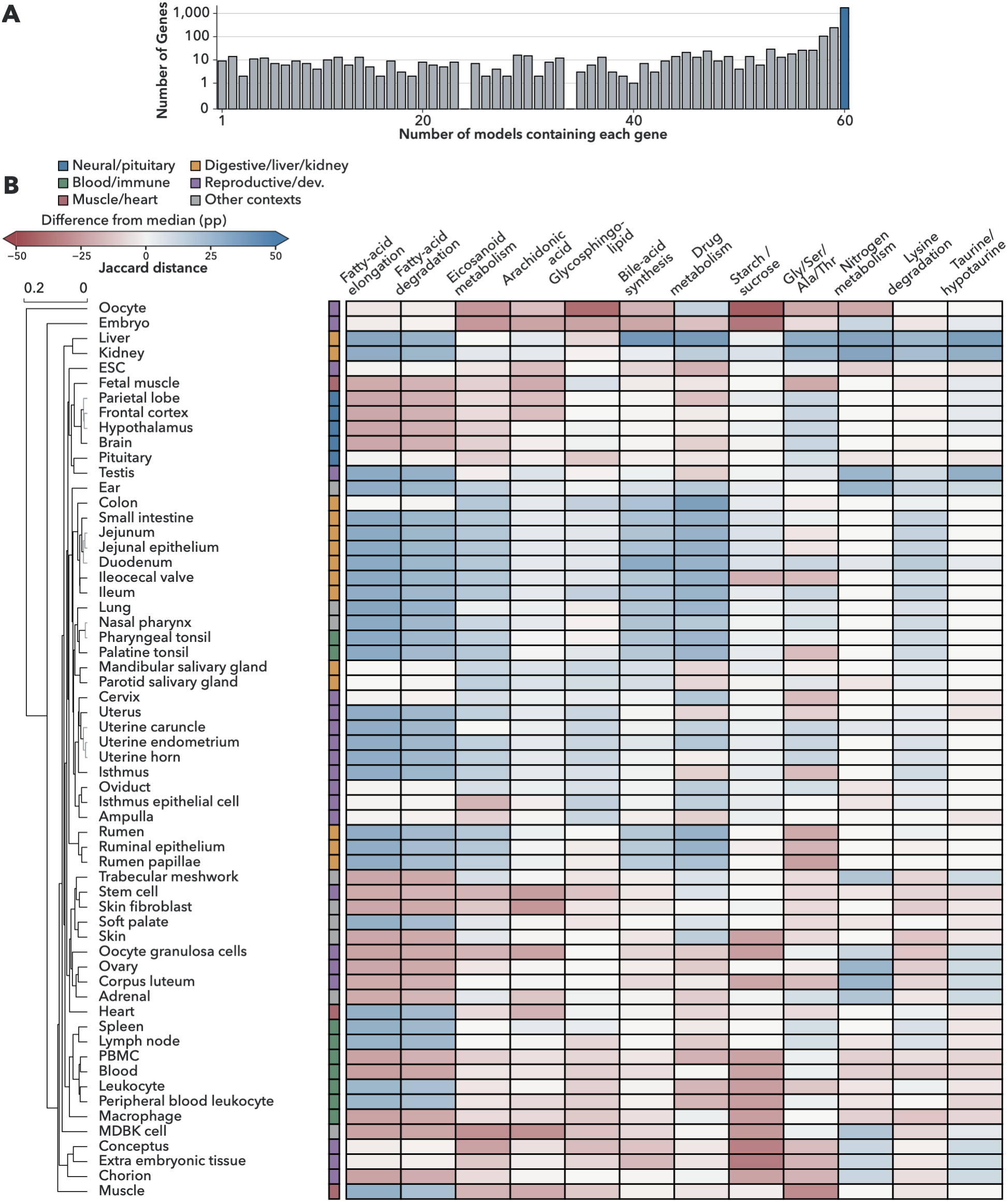
Shared gene content and tissue-associated differences in pathway retention. **A**. Distribution of gene-entry prevalence across the 60 models. Each bar reports the number of entries retained in exactly the number of models indicated on the horizontal axis. Of the 2,620 entries represented in at least one model, 1,755 (67.0%) occur in all 60. The vertical axis uses a symmetric logarithmic scale. **B.** Reaction retention across 12 selected metabolic subsystems. Retention is calculated relative to the corresponding subsystem inventory in parent iCow. Colors indicate percentage-point differences from the subsystem median across all 60 models: blue denotes higher retention, red lower retention and white the median. The color scale is capped at ±50 percentage points. Models are ordered by average-linkage hierarchical clustering of binary gene-entry membership using Jaccard distance. The adjacent color strip identifies tissue and cell-context groups.

To examine how gene content varied among tissue contexts, we clustered the models according to the presence or absence of retained genes. Brain, frontal cortex, parietal lobe and hypothalamus grouped together, as did rumen, rumen papillae and ruminal epithelium. Related groupings also appeared among intestinal segments, uterine tissues and several blood and immune-cell contexts (Fig. 6B).

We next compared reaction retention to identify the metabolic processes in which the tissue and cell models differed. For each of 185 metabolic subsystems, we calculated the percentage of its iCow reactions retained in each model (Supplementary Figs. 1-4). We displayed 12 selected subsystems in the model order defined by gene-based clustering, with colours showing percentage-point differences from each subsystem’s atlas median (Fig. 6B). Nitrogen metabolism varied little across most models, with half retaining 10 of the 16 iCow reactions. Fatty acid elongation and degradation showed much wider differences across tissues.

Each of the four brain models retained less than half of the iCow reactions assigned to fatty acid elongation and degradation. Both subsystems fell below their respective atlas medians, whereas retention of the glycine, serine, alanine and threonine subsystem was above its median in all four models. The pituitary model retained larger fractions of both fatty acid reaction sets than these brain models, placing it close to the corresponding atlas medians.

The adult muscle and heart models retained nearly complete fatty acid elongation and degradation reaction sets, as did liver and kidney. The liver model was also among those retaining the largest fractions of bile acid synthesis and drug metabolism reactions. Ruminal models retained broad sets of fatty acid and eicosanoid reactions. Their retention of the glycine, serine, alanine and threonine subsystem was below its atlas median, contrasting with the higher retention of these amino acid reactions in the four brain models.

## Discussion

Improving nutrient use in cattle requires understanding how tissues convert absorbed substrates into the metabolites needed for maintenance and production^4,6^. iCow brings the genes and reactions underlying these processes into a common biochemical framework. Its atlas of 60 tissue and cell models extends this framework across bovine contexts, providing a basis for examining how nutrient availability and gene function could affect the metabolic capabilities of individual tissues.

The reconstruction draws on the conservation of mammalian metabolic genes to combine curated Recon3D chemistry with complementary evidence from KEGG annotation of bovine proteins^16,23^. This combination extends the network beyond the reactions recovered through homology alone while building on accumulated mammalian biochemical knowledge. At matched draft stages, iCow and the Brown Swiss reconstruction, iCow.ch, recovered closely overlapping reaction repertoire. Their agreement indicates consistent reaction recovery across the two genome assemblies within a framework that also shares the human template and reuses iCow reaction definitions and metabolite mappings during iCow.ch reconstruction.

The value of this reaction repertoire lies in the metabolic functions it can support. Task-guided curation enabled iCow to carry out defined biosynthetic, energetic and nutrient-processing functions beyond biomass production^18,24^. These requirements connect network content to specific functional questions, providing a way to examine whether changes in the network preserve or disrupt an assigned capability. They also provide a reference for assessing future updates, allowing new biochemical evidence to be incorporated while checking that the model retains its intended functions.

Gene-reaction associations extend these analyses to questions about gene function. Under the same reaction classification, biochemical GPR coverage is 99.6% in iCow, compared with 82.6% in BtaSBML2986^14^ (Fig. 3C). This coverage makes a larger fraction of the biochemical network accessible to expression-based contextualization and gene perturbation analysis. The higher metabolite, reaction and gene annotation scores further document more complete annotation in these categories (Fig. 3B). These annotations help map molecular measurements onto the network and trace its components to the biochemical databases that support them.

Integrating CattleGTEx expression data through these gene-reaction links extended iCow from a generic reconstruction to tissue and cell models^15^. Whereas the reported application of BtaSBML2986 focused on cultured muscle satellite cells^14^, the atlas supports comparisons across a wider range of bovine contexts using a common reconstruction. The models retained a substantial shared gene repertoire alongside differences in pathway content. This shared foundation lets researchers examine tissue-associated differences within the same biochemical framework, as shown by the high retention of bile acid synthesis and drug metabolism reactions in the liver model. Differences in lipid pathways provide a further basis for examining how tissue context could affect metabolic dependencies. Brain models retained fewer fatty acid elongation and degradation reactions, whereas adult muscle and heart models retained nearly complete sets of these reactions (Fig. 6B). Comparing how these models respond to perturbation of a shared reaction could test whether their different pathways provide alternative routes for maintaining an assigned function. Such analyses would establish whether the structural differences observed across the atlas lead to distinct predicted dependencies.

Interpreting these predictions requires accounting for the evidence and constraints used to construct each model. The retained networks reflect expression evidence together with the parent reconstruction, expression thresholds, medium constraints, and assigned functional requirements. Reaction retention describes network composition, and successful task assessment establishes consistency with the specified construction criteria; neither measures metabolic flux or activity in the animal. Independent physiological measurements are needed to test whether the predicted capabilities and dependencies hold under the conditions of interest.

Additional molecular data could refine these predictions by constraining the metabolic possibilities represented in each model. Protein measurements could strengthen reaction evidence, while metabolite concentrations could inform thermodynamic constraints^12^. Enzyme kinetic information could support dynamic analyses of selected pathways^25^. Extending these analyses across tissues would require explicit constraints on inter-tissue exchange and the supply of microbial fermentation products to the host. These additions would relate the functions represented in the models more closely to specific physiological settings. By connecting bovine genes, reactions and defined functions across tissues, iCow provides a basis for turning questions about nutrient use into hypotheses that can be tested experimentally.

## Methods

### Homology-based draft reconstruction

We generated a bovine draft from a Recon3D-derived reference model^16^ using the RAVEN Toolbox^26^. Reference protein sequences were obtained from the NCBI RefSeq annotations of *Bos taurus* ARS-UCD2.0 (GCF_002263795.3; annotation release RS_2023_09) and *Homo sapiens* GRCh38.p14 (GCF_000001405.40; annotation release RS_2023_10). Recon3D gene identifiers were mapped to corresponding RefSeq protein accessions to make the model’s gene-protein-reaction rules compatible with the sequence identifiers.

We performed bidirectional BLASTP searches using the getBlast RAVEN function and generated drafts using the getModelFromHomology RAVEN function. The recorded calls retained the default filtering parameters: a BLASTP search E-value cutoff of 10^-4^, followed by homology-transfer filters requiring an E-value below 10^-30^, an alignment of at least 200 amino acids and sequence identity of at least 40%. We compared two homology-selection settings. Strictness 1 accepted protein pairs meeting these criteria in both search directions. Strictness 3 additionally restricted each query to its lowest-E-value hits before requiring reciprocal support, retaining ties^26^. We used the reciprocal-best-hit draft for subsequent reconstruction; it contained 5,457 reactions and 4,486 compartment-specific metabolite entries.

We then filtered the draft’s gene associations to prioritize known RefSeq protein records (NP_). Predicted-protein identifiers (XP_) were retained when they were associated with at least one reaction lacking an NP_ association. The remaining predicted-protein identifiers and residual human-template identifiers were removed from the gene-association inventory. This reduced the identifier count from 4,976 to 1,449, comprising 1,206 NP_ and 243 XP_ accessions, and yielded iCowV1. All 5,457 reactions retained gene associations, and the reaction and metabolite inventories, stoichiometry, bounds and objective remained unchanged.

### KEGG-based reconstruction and integration

To complement the homology-based draft, we generated a bovine KEGG reconstruction using RAVEN’s getKEGGModelForOrganism, the same bovine protein sequences and the precompiled eukaryotic KEGG release 105 profile hidden Markov models^17,26^ (euk90_kegg105). We applied an E-value cutoff of 10^-50^ and KO- and gene-level score-ratio thresholds of 0.8 and 0.3, respectively. Spontaneous reactions and entries with undefined stoichiometry or general, incomplete or unclear annotations were excluded. The resulting draft contained 2,392 reactions, 2,337 metabolites and 5,136 protein identifiers.

KEGG reactions were integrated into the homology-based draft through two complementary routes. First, we matched KEGG reaction identifiers to cross-references in the BiGG universal model^27^. Candidates whose BiGG identifiers were already present, or whose names indicated chloroplast or flagellar functions, were excluded. Compartment suffixes were standardized, and identical normalized reaction formulae were consolidated. The retained reactions were added with their bovine gene-protein-reaction associations, introducing new metabolite entries through their equations and additional protein identifiers through their gene associations. This step added 1,065 reactions, 904 compartment-specific metabolite entries and 573 protein identifiers, producing a draft with 6,522 reactions, 5,390 metabolites and 2,022 protein identifiers.

For KEGG reactions without a direct BiGG reaction match, we harmonized the constituent metabolites using BiGG cross-references supplemented by ModelSEED annotations^27,28^. Glycan-containing equations were excluded. Metabolites received BiGG identifiers where mappings were available and retained their KEGG identifiers otherwise; these metabolites were initially assigned to the cytosol. The reactions retained their KEGG identifiers and were incorporated with the corresponding bovine gene associations, reversibility and flux bounds. Adding these 1,444 reactions produced a draft containing 7,966 reactions, 6,547 metabolites and 2,588 protein identifiers.

We also incorporated complementary evidence from an earlier bovine reconstruction that combined cattle-human orthology with gene evidence from bovine macrophages. Candidate reactions were compared with the integrated draft by identifier, and 260 absent reactions were added using Recon3D reaction definitions and mapped gene associations. Finally, we added the Recon3D biomass reaction^16^, yielding the V5 reconstruction with 8,227 reactions, 6,665 metabolites and 2,705 protein identifiers. Intermediate models and reaction-addition records were retained to document each integration step.

### Exchange and transport completion and model configuration

We expanded exchange and transport coverage using Recon3D^16^. Exchange candidates were initially identified from reaction names containing “Exchange of”, and transport candidates from names containing “transport” or “Transport”. Candidates whose identifiers were absent from the draft were added, and the exchange inventory was supplemented with reactions required by the reconstruction medium. Exchange coverage and reaction equations were subsequently corrected and completed during curation. The resulting model contained all 1,559 exchange identifiers in the Recon3D reference and five additional medium exchanges. Transport-name matching introduced 1,254 reactions.

The reconstruction medium comprised 44 exchangeable components defined by an RPMI-derived list, including amino acids, vitamins, glucose and inorganic components (Supplementary Table 2, worksheet “Reconstruction medium”). Newly added exchanges permitted secretion up to 50 mmol gDW^-1^ h^-1^, while uptake was enabled only for the designated medium components. Their maximum uptake rate was initially 10 mmol gDW^-1^ h^-1^ and was increased to 20 mmol gDW^-1^ h^-1^ during functional curation, before biomass gap filling. Newly added transport reactions initially permitted flux in both directions, with a maximum flux of 50 mmol gDW^-1^ h^-1^. We chose this limit to restrict very large fluxes. Other intracellular reactions retained curated bounds allowing fluxes up to 100 mmol gDW^-1^ h^-1^.

Compartments were assigned from metabolite identifier suffixes, with nine compartments represented in the curated model. ATP maintenance was represented by hydrolysis of ATP and water to ADP, inorganic phosphate and a proton, with a minimum flux of 1.07 mmol gDW^-1^ h^-1^ and a maximum of 50 mmol gDW^-1^ h^-1^.

### Functional curation and gap filling

We checked the assembled reaction network for structural inconsistencies, identifying duplicate reactions by identical columns in the stoichiometric matrix. Cleanup removed redundant entries, reactions lacking stoichiometric coefficients and reactions assigned to unsupported compartments, including periplasmic reactions introduced during KEGG-to-BiGG mapping. Metabolites that did not participate in retained reactions and gene identifiers unused by the retained gene-protein-reaction rules were also removed.

Reaction mass and charge balance were assessed using the COBRA Toolbox and RAVEN^26,29^. Targeted feasibility tests examined whether the network permitted ATP production with only inorganic nutrients available or pyruvate production from inorganic carbon. A separate test examined net oxygen production when oxygen uptake was blocked, with the remaining medium constraints retained. For this test, we iteratively restricted the reaction directions that enabled oxygen production. The diagnostic inputs, required outputs and flux limits are listed in Supplementary Table 2 (worksheet “Diagnostic conditions”). Supplementary Table 3 lists the imbalance candidates and the oxygen-containing reactions active in the saved diagnostic solution in the “Imbalance candidates” and “Oxygen diagnostic” worksheets, respectively.

To identify gaps affecting biomass synthesis, we maximized a demand reaction for each biomass component individually under the RPMI-derived medium. Maximum fluxes below 10^-6^ mmol gDW^-1^ h^-1^ were treated as zero. Eight cytosolic components could not be produced: phosphatidylinositol, phosphatidylcholine, phosphatidylethanolamine, cholesterol, phosphatidylglycerol, phosphatidylserine, sphingomyelin and cardiolipin. These gaps were addressed using the NICEgame workflow, with candidate reactions supplied by a thermodynamically curated Recon3D reference^30^. The optimization used stoichiometric constraints and sought to minimize the number of reactions added to support biomass production. Thirteen reactions were selected and added to address the precursor gaps (Supplementary Table 3, worksheet “Biomass additions”).

To assess metabolic functions beyond biomass synthesis, we used 56 tasks adapted from published essential mammalian functions and 186 CellFie-derived tasks^18,24^. An additional 19 verification tasks represented conversions expected to remain infeasible. Each task specified the available inputs, permitted outputs and required conversion. Failed expected functions prompted examination of missing reactions, transport steps and restrictive bounds. For unexpectedly feasible verification tasks, we examined the reactions permitting the conversion. These tests guided the addition of nine supporting reactions and changes to the bounds of five existing reactions (Supplementary Table 3, worksheets “Task additions” and “Task bound changes”). Task acceptance required the curated model to support the expected functions while keeping the verification tasks infeasible.

We annotated iCow genes with Entrez Gene^31^, RefSeq^32^, UniProt^33^ and KEGG^34^ identifiers where available. Metabolite annotations included molecular formulas, chemical structure identifiers and database cross-references. Reaction annotations included identifiers from BiGG^27^, KEGG^35^, MetaNetX^36^, ModelSEED^28^, BioCyc^37^, Reactome^38^, Rhea^39^ and BRENDA^40^. We also assigned Systems Biology Ontology terms to genes, metabolites and reactions, including terms that distinguish biochemical, transport, exchange and biomass reactions. To summarize the metabolic content of iCow, we grouped synonymous and related subsystem labels into 74 metabolic families. For example, fatty acid synthesis, elongation and oxidation were grouped under fatty acid metabolism. We excluded technical labels such as transport and exchange, along with KEGG labels for non-mammalian pathways, from the family assignments. We counted each reaction identifier once per family, even when several of its labels mapped to that family. Reactions assigned to more than one family contributed once to each. We ranked the families by their number of distinct reactions and included both families tied for twentieth place in Fig. 2B.

We exported the annotated model in MATLAB and SBML formats and checked the two representations for agreement in identifiers, compartments, stoichiometry, flux bounds and objective coefficients. Model consistency and annotation quality were assessed using MEMOTE^19^. Overall and component scores for iCow and Recon3D were obtained from locally generated reports, while corresponding scores for BtaSBML2986 were taken from its authors’ published assessment.

### Reconstruction from the Brown Swiss genome

We reconstructed iCow.ch from the Brown Swiss genome assembly GCA_914753205.1 to assess reaction recovery from a second bovine assembly. The genome was annotated using NCBI EGAPx v0.5.2 with *Bos taurus* taxonomy identifier 9913 and ProSplign protein alignments, without RNA-sequencing evidence^41^. The annotation yielded 25,860 protein isoforms representing 19,938 protein-coding loci. We selected one representative protein per locus, prioritizing models without low-quality or sequence-discrepancy flags, followed by the longest sequence and lowest EGAPx isoform number.

We generated a homology-based draft using a Recon3D-derived reference and bidirectional BLASTP searches implemented in RAVEN^16,26^. The reference model’s gene inventory was rebuilt from the RefSeq protein accessions present in its gene-protein-reaction rules. We assembled a human reference FASTA containing the corresponding 1,853 protein sequences, supplementing sequences missing from the original human FASTA with additional RefSeq records. BLASTP searches used an initial E-value cutoff of 10^-4^. Homology transfer required an E-value below 10^-30^, an alignment of at least 200 amino acids and sequence identity of at least 40%. We used RAVEN strictness 3 to retain reciprocal best hits, including ties.

A KEGG draft was generated from the representative iCow.ch proteome using organism code *bta* and the KEGG105 profiles, reaction filters and score thresholds described above. KEGG-supported reactions were integrated with the homology draft using the reaction definitions and compound mappings established for iCow. Added reactions received gene-protein-reaction associations and flux bounds from the iCow.ch KEGG reconstruction, while reactions already present in the homology draft retained their existing definitions and gene associations. We compared iCow.ch with iCow after homology and KEGG integration, corresponding to the V3 stage, before exchange and transport completion and functional curation. Shared and model-specific reaction sets were determined by exact identifier matching. Each reaction was assigned to the reconstruction step in which it first appeared to distinguish homology-derived content from the two KEGG integration routes.

### Comparison with BtaSBML2986

We compared the size, reaction composition and gene associations of iCow with those of BtaSBML2986, using version 1 of the generic model deposited in Zenodo record 19810525^14^. Model dimensions and gene associations were extracted directly from the SBML files. Metabolites were counted as compartment-specific entries, and gene counts included all declared gene products, with unreferenced entries counted separately. A reaction was considered gene-associated when its SBML gene-protein-reaction annotation referenced at least one gene product.

To compare reaction composition consistently, we applied the same structural classification to both models. Reactions with at most one distinct metabolite participant were classified as boundary or exchange reactions. Those with multiple participants spanning at least two compartments were classified as transport or translocation reactions. All remaining reactions were classified as intracellular biochemical conversions. We calculated the number and proportion of gene-associated reactions within each category.

Subsystem comparisons used the complete iCow annotations and the subsystem groups encoded in the BtaSBML2986 SBML file. After standardizing whitespace and excluding technical annotation categories, we restricted the comparison to 75 biological subsystem labels whose names matched exactly between models. For each label, we counted the distinct reactions assigned to it and expressed this count as a percentage of all reactions in the corresponding model. Reactions with multiple subsystem annotations contributed once to each applicable label.

### Core-network extraction and comparison

We generated core metabolic networks from iCow and the thermodynamically curated Recon3D model distributed with redHUMAN using redGEM^20,21^. Both reductions were performed in this study. To compare reaction content around central metabolism, we selected the same subsystems in both models: glycolysis and gluconeogenesis, the tricarboxylic acid cycle, the pentose phosphate pathway, glutamate metabolism, reactive oxygen species detoxification, glycine, serine, alanine and threonine metabolism, and the urea cycle. The electron transport chain was also included.

redGEM expanded these subsystems through a directed graph search. The maximum path length searched was three reaction steps (L = 3), and the degree of connection was set to one (D = 1). This selected reactions connecting metabolites within or between the chosen subsystems in a single step. Additional reactions were included when all their substrates and products were already present in the resulting core network. Inorganic metabolites were identified automatically, and curated cofactor pairs were excluded from the connectivity analysis. The reductions were performed with redGEMX, lumpGEM, thermodynamic constraints and postprocessing disabled. Both models were reduced using the same redGEM settings, with the exchange bounds specified in their respective input models

We identified shared reactions by matching reaction identifiers between the core models and compared their stoichiometric coefficients and flux bounds. Reaction composition was assessed using the biochemical, transport and boundary reaction categories defined in the preceding subsection. For exchange, demand and sink reactions present only in the human core model, we examined their flux bounds and checked whether the corresponding reactions were present in iCow before reduction. Subsystem annotations were mapped to 20 common biological pathway categories. Shared reactions received pathway assignments supported by either model, and each reaction was counted once within every applicable pathway.

### cGTEx data and sample quality control

We used the cGTEx read-count matrix and associated sample metadata^15^. The matrix contained counts for 27,607 genes across 8,742 RNA-sequencing samples. We matched sample identifiers between the count matrix and metadata, identifying 8,642 samples represented in both sources. Sequencing depth and mapping rates were obtained from the sample metadata. Library size was calculated as the sum of gene counts, and a gene was considered detected when its count was greater than zero. We excluded 97 samples with zero-count libraries and samples lacking the required quality metrics. Samples used for expression analysis were required to have at least 10 million clean reads and a mapping rate of at least 70%. These criteria retained 5,668 samples.

Tissue and cell-type groups were defined using the tissue class and tissue name recorded in the metadata. Groups were eligible for reconstruction when they contained at least ten samples meeting the expression-analysis criteria and had median clean-read counts, mapping rates and detected-gene counts of at least 10 million, 60% and 10,000, respectively. These medians were calculated across all samples assigned to each group, omitting missing values. Expression summaries were calculated using only samples that met the individual quality criteria. This identified 62 eligible tissue and cell-type groups represented by 4,969 qualifying samples.

### Gene mapping and expression classification

We mapped cGTEx Ensembl^42^ gene identifiers to the gene identifiers in iCow, which were predominantly RefSeq protein accessions. Mappings were assembled from Ensembl release 108 gene, transcript, protein and cross-reference annotations for ARS-UCD1.2, supplemented with NCBI RefSeq-UniProt links. Matching prioritized exact protein and RefSeq accession matches, followed by Entrez Gene identifiers, UniProt accessions and RefSeq matches after removal of accession version suffixes. Only the highest-priority evidence available for each cGTEx gene was used. Gene symbols were retained as annotations but were not used to assign mappings. Non-ambiguous mappings to multiple model gene identifiers were retained, whereas mappings involving conflicting Entrez gene assignments were excluded. The accepted mappings linked 1,592 cGTEx genes to 2,550 of the 2,655 gene identifiers in iCow.

Raw counts were normalized separately within each eligible tissue or cell-type group using the trimmed mean of M-values (TMM) method implemented in edgeR, including only samples that met the quality criteria described above^43,44^. Counts per million (CPM) were calculated using TMM-adjusted library sizes. Expression was summarized by the median CPM and the expression prevalence, defined as the fraction of qualifying samples with CPM greater than 0.1. When a cGTEx gene mapped to several model gene identifiers, its expression evidence was assigned to each. When several cGTEx genes mapped to the same model gene identifier, the maximum median CPM and maximum prevalence were retained independently before classification. For the primary atlas, model genes were classified as high confidence when median CPM was at least 2 and prevalence was at least 0.75. Genes were classified as absent when median CPM was below 0.1 and prevalence was below 0.20. All remaining genes with mapped expression evidence were classified as uncertain, while model genes without usable mapped evidence were classified as unknown.

### Reaction scoring and tissue-model extraction

We calculated reaction-level expression support from the gene-expression classes and iCow gene-protein-reaction (GPR) rules. High-confidence, uncertain and absent genes received support values of 1, 0.5 and 0, respectively, while genes with unknown expression remained unscored. For scored components, AND relationships representing enzyme complexes took the minimum support value, whereas OR relationships representing alternative enzymes took the maximum^45^. These operations assigned reactions to the corresponding expression-support classes.

Unknown expression evidence was handled explicitly within mixed GPR rules. For an AND relationship containing an unknown component, support was classified as absent if another required component was absent, and as unknown otherwise. For an OR relationship, high-confidence support took precedence, followed by uncertain support; an unknown alternative determined the classification only when neither was available. These rules were applied recursively to nested GPRs. Reactions without gene associations formed a separate non-GPR class. Where gene associations were available only in the reaction-gene matrix, the associated genes were evaluated as alternatives.

Tissue models were extracted using a custom task-constrained workflow informed by the expression-supported core used in hepatocyte reconstruction^22^. High-confidence reactions formed the core. Exchange reactions represented in any of the defined media were protected from removal during initial extraction, together with the targets, required input exchanges and specified supporting reactions of applicable positive metabolic tasks. Protection retained these reactions independently of their expression-support class.

The medium assigned to each tissue was imposed during flux consistency checking. Uptake was disabled through all exchange reactions while secretion bounds were retained. Uptake was then permitted for the designated medium components. These components had uptake limits of 20 mmol gDW^-1^ h^-1^ and secretion limits of 50 mmol gDW^-1^ h^-1^, except folate, thiamin, riboflavin, biotin and vitamin B12, whose uptake was limited to 1 mmol gDW^-1^ h^-1^.

We assessed flux consistency using FASTCC to identify reactions capable of carrying steady-state flux under the medium assigned to each tissue^46^. The flux threshold was 10^-6^ mmol gDW^-1^ h^-1^, with a numerical zero cutoff of 10^-7^ mmol gDW^-1^ h^-1^. The initial tissue model retained all high-confidence and protected reactions, together with non-GPR reactions identified as flux-consistent by FASTCC. These models were subsequently evaluated against the required metabolic tasks, with supporting reactions added through the rescue procedure described below.

### Task preservation, weighted rescue and model acceptance

Each tissue model was required to satisfy 11 global metabolic tasks and the applicable tissue-specific tasks. Task definitions specified the medium, required substrate inputs, target reaction and minimum target flux. Four negative control tasks assessed extrahepatic cholate secretion, cellulose fermentation to acetate in rumen tissues, methanogenesis and lactose secretion outside mammary tissue. These controls were applied according to tissue and were required to remain unsupported. Before each assessment, the task-specific medium was applied and uptake through each required input exchange was enforced at a minimum of 10^-6^ mmol gDW^-1^ h^-1^. We maximized the designated target flux to determine task feasibility. Positive tasks required target fluxes of at least 10^-3^ mmol gDW^-1^ h^-1^ for secretion and 10^-6^ mmol gDW^-1^ h^-1^ for other reaction targets. Biomass tasks required 10^-3^ h^-1^, and the global ATP-maintenance task required 1.07 mmol gDW^-1^ h^-1^. Negative tasks used a target-flux threshold of 10^-6^ mmol gDW^-1^ h^-1^.

When a positive task failed, we selected supporting reactions from the parent iCow network using mixed-integer linear programming (MILP). High-confidence and protected reactions were available without penalty. All other parent reactions formed the optional set *O*. For each failed task *t*, we solved:

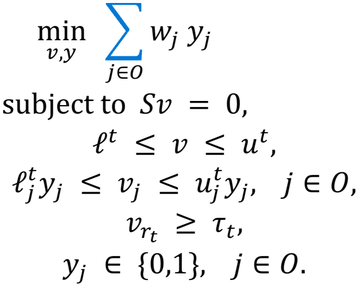

Here, *S* is the parent stoichiometric matrix, *v* is the reaction-flux vector, and *ℓ^t^* and *u^t^* are the bounds after applying the task medium, required substrate uptake and target-reaction settings. The target reaction *r_t_* was required to reach its threshold *τ_t_*. For each optional reaction, the binary variable *y*_j_ controlled whether it could carry flux, and *w*_j_ specified its penalty.

Penalties were 1.5 for non-GPR reactions, 2 for uncertain reactions, 4 for reactions with unknown or otherwise unscored expression support, and 7 for reactions classified as absent. The absent class comprised reactions assigned zero support by the expression-based GPR classification described above. These reactions remained available for functional recovery at the highest penalty. Optional reactions selected by a successful rescue solution were added when they were missing from the tissue model (Supplementary Table 8). Selection required a binary value greater than 0.5 or an absolute flux greater than 10^-7^ mmol gDW^-1^ h^-1^.

For each tissue model, we allowed up to three rounds of reaction addition and task reassessment, attempting rescue at most once per failed positive task. We solved each rescue problem through the CPLEX 22.1.1.0 Python interface using four threads, a time limit of 240 s per task and a relative optimality gap of 0.001. We set the feasibility, optimality and integrality tolerances to 10^-9^. For each successful rescue, we fixed the binary reaction-selection variables to their rounded values and solved the resulting linear program to confirm that the selected reactions could support the required task flux. After reloading each tissue model, we independently reassessed all applicable tasks in COBRApy^47^ with CPLEX, using feasibility and optimality tolerances of 10^-9^.

All applicable tasks were reassessed after reaction addition. If a negative control became feasible, its target reaction could be removed provided it was not listed among the targets, required inputs or supporting reactions of a positive task. All tasks were then reassessed, with up to three rounds of removal permitted. Models were accepted when every applicable positive task reached its prescribed threshold and every negative control remained below its threshold or lacked a required target or input reaction. MATLAB and SBML exports were reloaded through COBRApy, and their reaction, metabolite and gene counts were checked for agreement.

### Atlas-wide structural analyses

For each of the 60 accepted tissue models, we calculated the percentages of iCow reactions, metabolites and model gene identifiers retained. Metabolites in different compartments were counted separately. Gene prevalence was defined as the number of tissue models containing each identifier, with the shared core comprising identifiers retained in all 60 models.

Relationships among tissue models were examined using the presence or absence of model gene identifiers. We calculated pairwise Jaccard distances and applied average-linkage hierarchical clustering. The resulting tissue order was used to display subsystem retention across the atlas.

Subsystem analysis included 185 metabolic subsystem annotations after excluding exchange, transport and miscellaneous categories. For each tissue, subsystem retention was calculated as the percentage of the corresponding iCow reactions retained in that model. Duplicate reaction-subsystem assignments were removed, and reactions annotated to several subsystems contributed once to each. Heatmap values represented percentage-point differences from the median retention across the 60 tissue models for each subsystem. Twelve subsystems were selected manually to illustrate variation across several metabolic themes, and Supplementary Figs. 1-4 show all 185. Supplementary Table 9 gives the parent and retained reaction counts and the absolute retention percentages. For the four supplementary figures, subsystems were ordered by average-linkage clustering using Euclidean distances between retention profiles centred and scaled to unit standard deviation across tissues.

### Software and reproducibility

Model reconstruction and comparative analyses used MATLAB with RAVEN^26^, the COBRA Toolbox^48^, NICEgame^30^ and redGEM^20^. Model optimization used CPLEX 12.10.0.0. Atlas construction combined expression normalization in R using edgeR^44^ with Python 3.10 scripts using pandas, NumPy, COBRApy and SciPy^49^. FASTCC and task-feasibility calculations used COBRApy with CPLEX. Structural analyses and hierarchical clustering used NumPy, pandas and SciPy, and figures were generated with Matplotlib.

### Author Contributions

VH, MM, OK and EV conceived the study. MM led the initial work and supervised KM, who built a preliminary bovine metabolic model using macrophage gene expression data. OK then led the project and built iCow from a new draft, incorporating selected reactions from KM’s model. OK, EV and VH developed the methodology. OK curated the data, developed the software, constructed the tissue atlas, performed the analyses, prepared the figures, and drafted the manuscript. OK, EV and VH reviewed and edited the manuscript. EV and VH managed and supervised the study. VH secured funding and provided resources.

## Materials & Correspondence

Further information and requests for resources should be directed to and will be fulfilled by the corresponding author, Vassily Hatzimanikatis. The workflow and the models used in this study are available at the LCSB GitHub https://github.com/EPFL-LCSB/iCow. The iCow models and supporting study inputs will be available on Zenodo (https://doi.org/10.5281/zenodo.25198686).

