## Supplementary materials for "iCow enables an atlas of genome-scale metabolic models across bovine tissues and cell types"

Correspondence to Vassily Hatzimanikatis (vassily.hatzimanikatis@epfl.ch).


#### Contents

Extended Data Figs. 1-4 cover reconstruction curation and atlas acceptance. Supplementary Figs. 1-4 show reaction retention in 185 subsystems across the same 60 context models. The nine workbooks contain the underlying inventories, conditions and results.



| Item | Contents | Page |
| --- | --- | ---: |
| Extended Data Fig. 1 | Subsystem representation in iCow and BtaSBML2986 | 2 |
| Extended Data Fig. 2 | Reaction changes during heme and ATP curation | 3 |
| Extended Data Fig. 3 | RNA-seq library coverage across the atlas | 4 |
| Extended Data Fig. 4 | Tissue-assigned tasks and safeguards | 5 |
| Supplementary Fig. 1 | Subsystems 1-47, including drug and steroid metabolism | 6 |
| Supplementary Fig. 2 | Subsystems 48-93, including bile-acid synthesis and the pentose phosphate pathway | 7 |
| Supplementary Fig. 3 | Subsystems 94-139, including fatty-acid elongation and degradation | 8 |
| Supplementary Fig. 4 | Subsystems 140-185, including 22 with constant retention | 9 |
| Supplementary Tables 1-9 | Workbooks for reconstruction, benchmarking and the atlas | 10 |

### Extended Data Fig. 1

#### Subsystem representation in the bovine reconstructions

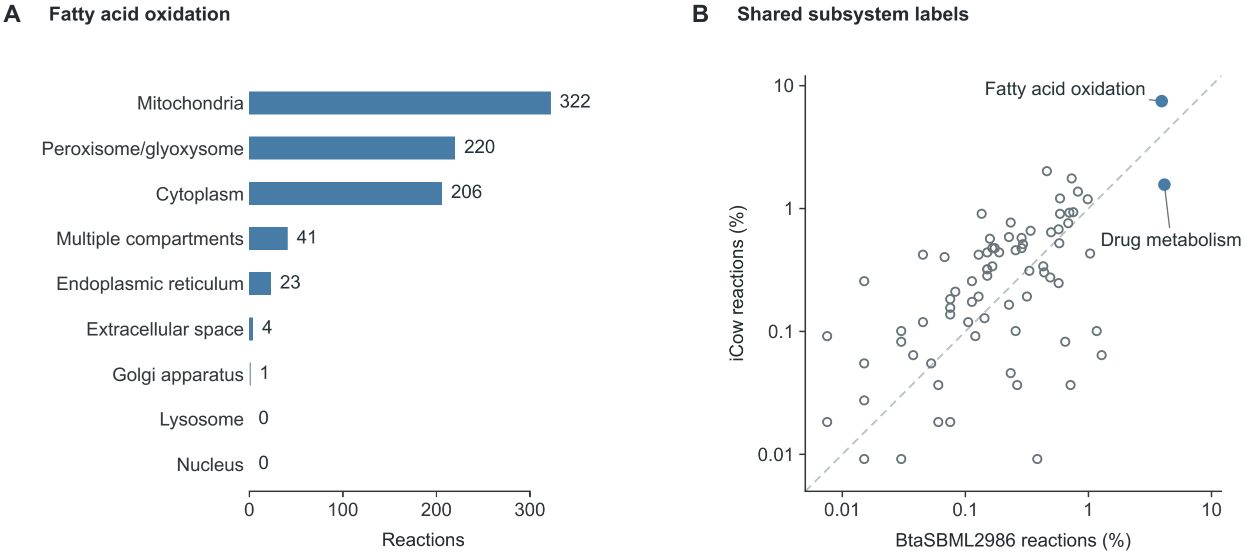



**A.** Compartment assignments for the 817 iCow reactions annotated as fatty acid oxidation. Each reaction contributes once. The multiple-compartment class contains reactions with metabolites in more than one compartment. **B.** Each point represents one of 75 subsystem labels shared verbatim by iCow and BtaSBML2986. Both axes use logarithmic scales and give the percentage of the model’s full reaction inventory assigned to each label (10,919 reactions in iCow and 13,278 in BtaSBML2986). The dashed line marks equal shares. Filled points identify fatty acid oxidation and drug metabolism. Subsystem assignments overlap, and the reconstructions differ in how they subdivide fatty acid oxidation.

##### Counts for the two labelled subsystems in panel B

| Subsystem annotation | iCow, reactions (%) | BtaSBML2986, reactions (%) |
| --- | ---: | ---: |
| Fatty acid oxidation | 817 (7.48%) | 523 (3.94%) |
| Drug metabolism | 171 (1.57%) | 550 (4.14%) |

All 75 shared subsystem labels are listed in Source Data for Extended Data Fig. 1.

##### Extended Data Fig. 2

### Reaction changes during curation of heme synthesis and ATP production

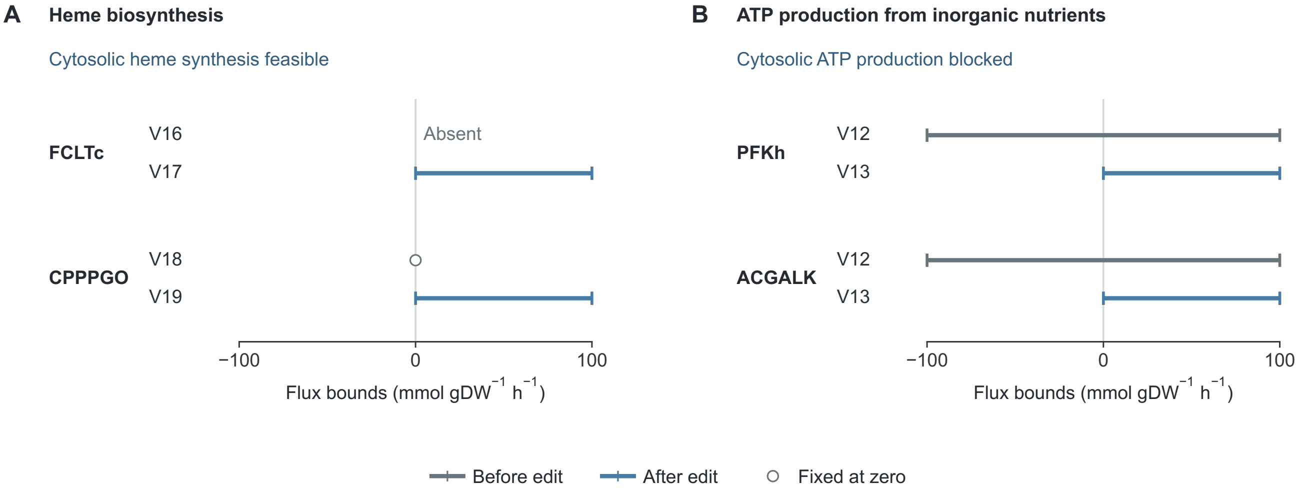


**A.** Cytosolic ferrochelatase (FCLTc) was added in V17, and coproporphyrinogen oxidase (CPPPGO) was reopened in V19. The curated model supported cytosolic heme synthesis with oxygen, ammonium, glucose and ferrous iron supplied. **B.** The reverse directions of phosphofructokinase (PFKh) and N-acetylgalactosamine kinase (ACGALK) were closed between V12 and V13. These were two of the changes made during ATP curation. The diagnostic required cytosolic ATP production of 3 mmol $gDW^{-1}$ $h^{-1}$ with uptake restricted to 12 inorganic exchanges. The blocked outcome describes the collective corrections. Both panels show allowed flux bounds on the same scale before (grey) and after (blue) each edit. The open circle marks a reaction fixed at zero. gDW, grams of dry weight.

#### Uptake permitted in the ATP diagnostic

| Medium component | Exchange ID | Medium component | Exchange ID |
| --- | --- | --- | --- |
| Bicarbonate | EX_hco3_e | Oxygen | EX_o2_e |
| Calcium | EX_ca2_e | Potassium | EX_k_e |
| Carbon dioxide | EX_co2_e | Proton | EX_h_e |
| Chloride | EX_cl_e | Sodium | EX_na1_e |
| Magnesium | EX_mg2_e | Sulfate | EX_so4_e |
| Orthophosphate | EX_pi_e | Water | EX_h2o_e |

Maximum uptake was 20 mmol $gDW^{-1}$ $h^{-1}$ per listed exchange. The full diagnostic conditions are in Supplementary Table 2.

**Extended Data Fig. 3**

### RNA-seq libraries used to build the bovine tissue atlas

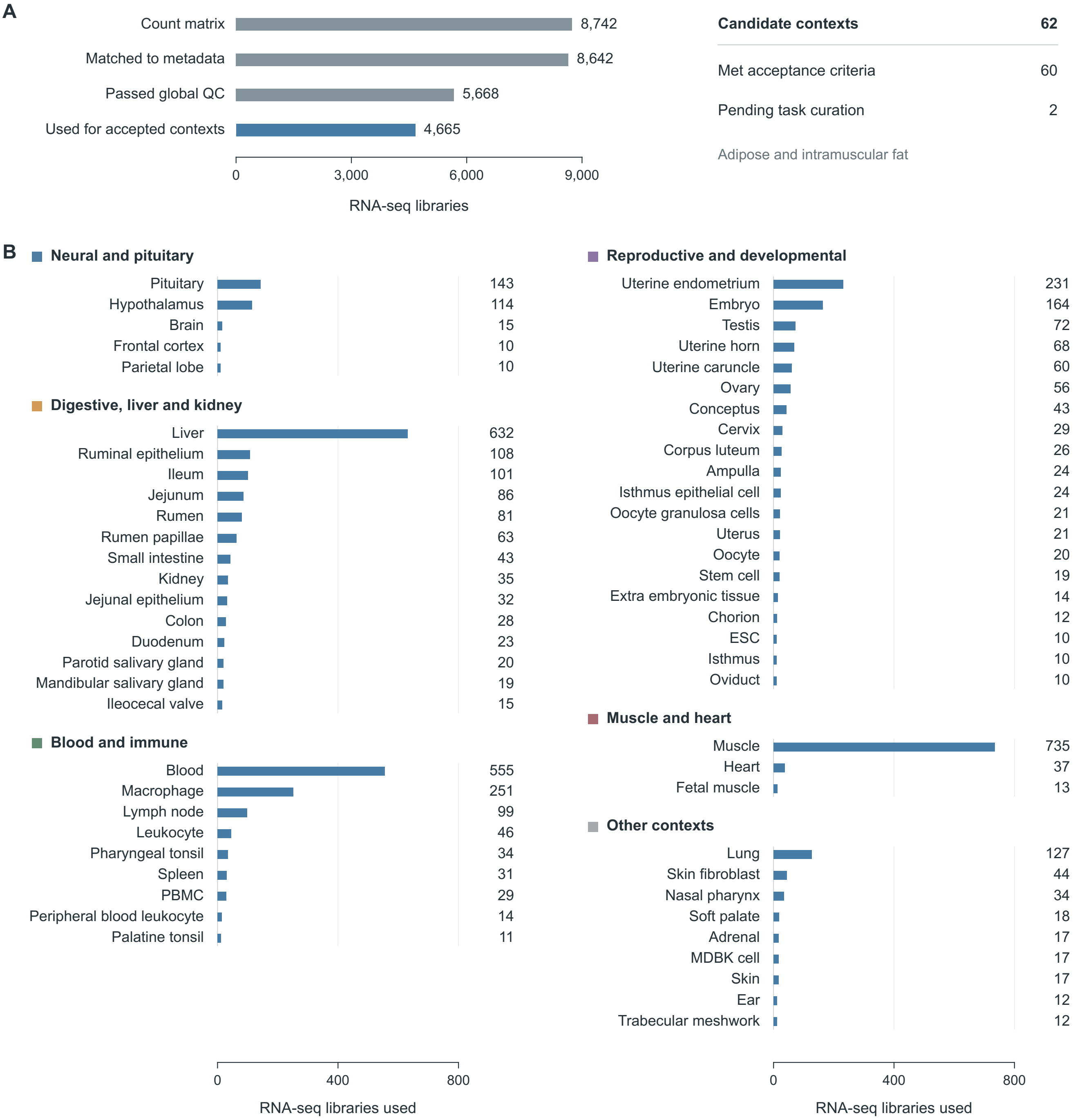



**A.** Number of RNA-seq libraries at each inclusion stage. Global quality control required at least 10 million clean reads, a mapping rate of at least 70% and nonzero counts. Of 62 candidate contexts, 60 met the model acceptance criteria. Adipose and intramuscular fat remained pending task curation. **B.** Libraries used for each accepted context, ranked by count within six predefined display groups. Both columns use the same scale. The 4,665 library accessions are unique across the 60 contexts.

**Extended Data Fig. 4**

### Tissue-assigned functions and safeguards in the bovine atlas

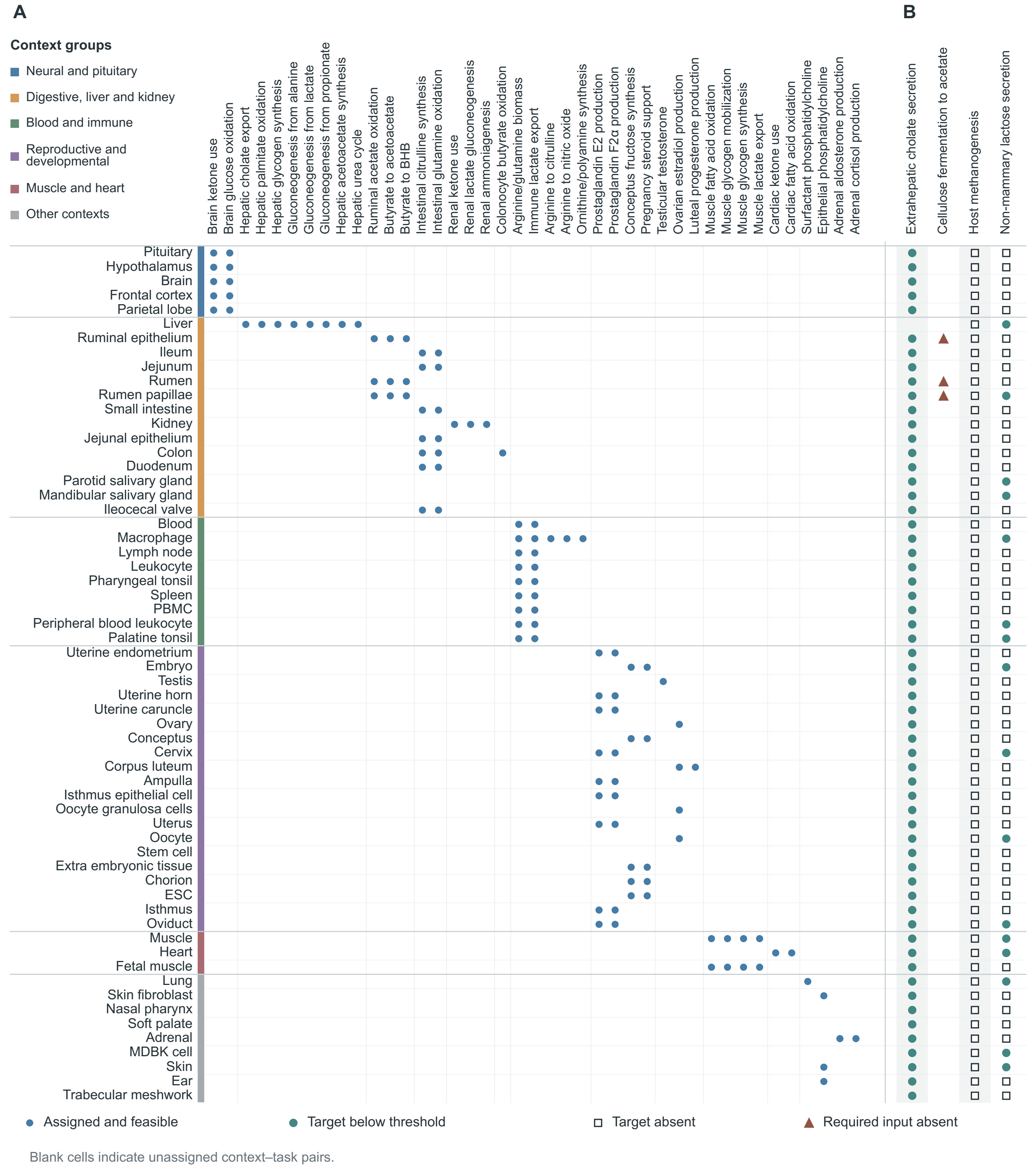



**A.** Filled blue circles mark the 116 assigned and feasible context-task pairs across 41 tissue-specific tasks. Contexts follow the six display groups and row order of Extended Data Fig. 3B. **B.** Among 182 assigned safeguards, 75 had an optimized target flux below threshold (teal circles), 104 lacked the target reaction (open squares) and three lacked a required input (triangles). Blank cells indicate unassigned pairs, including 58 safeguard pairs. All 660 global task checks were feasible across the 60 accepted contexts. Together, the 958 checks formed the task criteria for model acceptance. BHB, β-hydroxybutyrate. Supplementary Table 7 lists the task definitions and media.

### Supplementary Fig. 1

#### Drug and steroid metabolism across context models

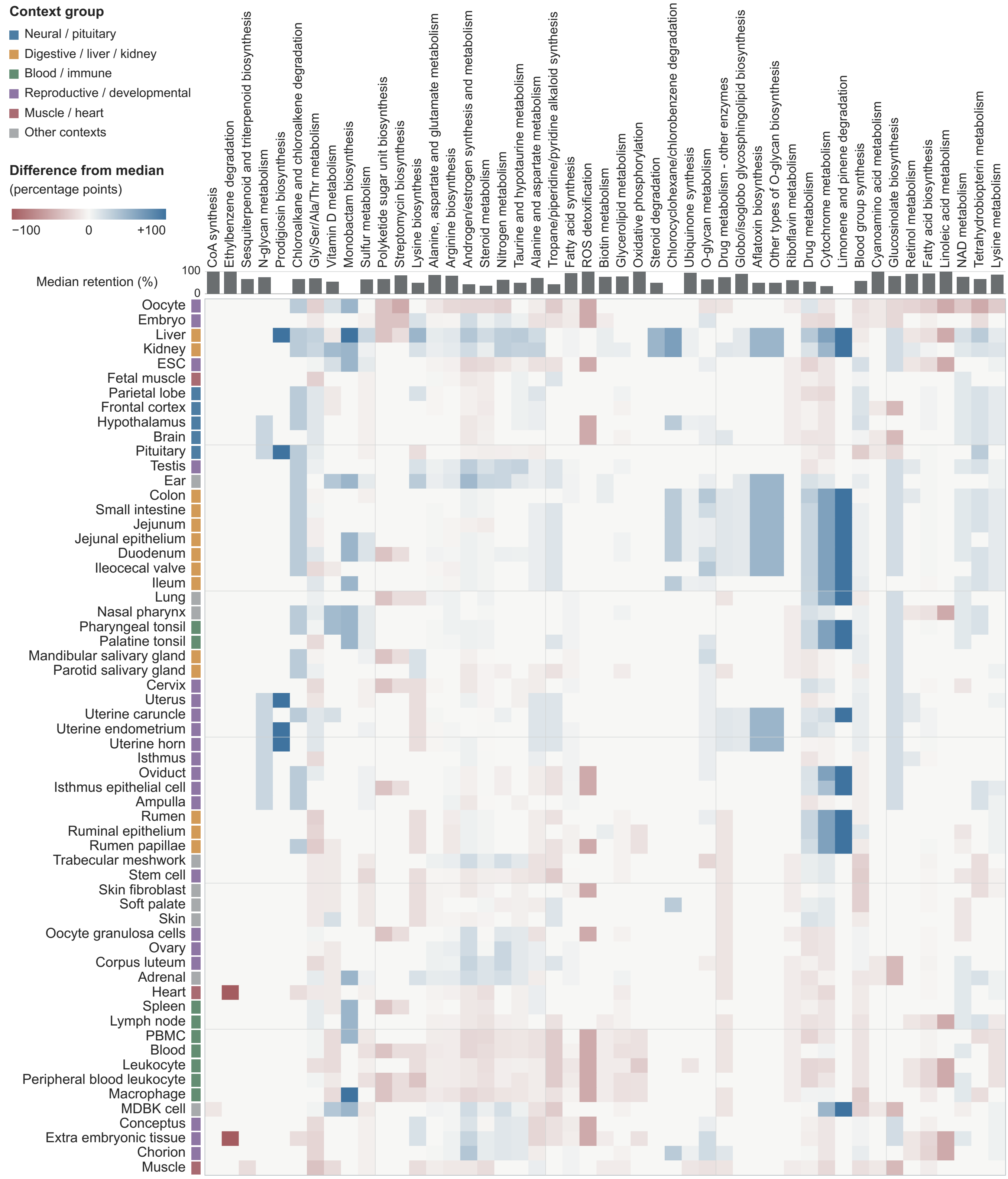


Columns 1-47 of 185. The liver model retains 152 of the 171 drug-metabolism reactions and the brain model retains 72. Bars show median retention across 60 models. Cells show the percentage of distinct parent subsystem reactions retained, minus that median. White marks the median. Rows follow the gene-content order and group colours of Figure 6. Columns follow average-linkage clustering of standardized retention profiles (Euclidean distance). Subsystems overlap. ESC, embryonic stem cells. MDBK, Madin-Darby bovine kidney cells. PBMC, peripheral blood mononuclear cells. Supplementary Table 9 gives counts, absolute percentages and full subsystem names.

**Supplementary Fig. 2**

### Bile-acid synthesis and the pentose phosphate pathway

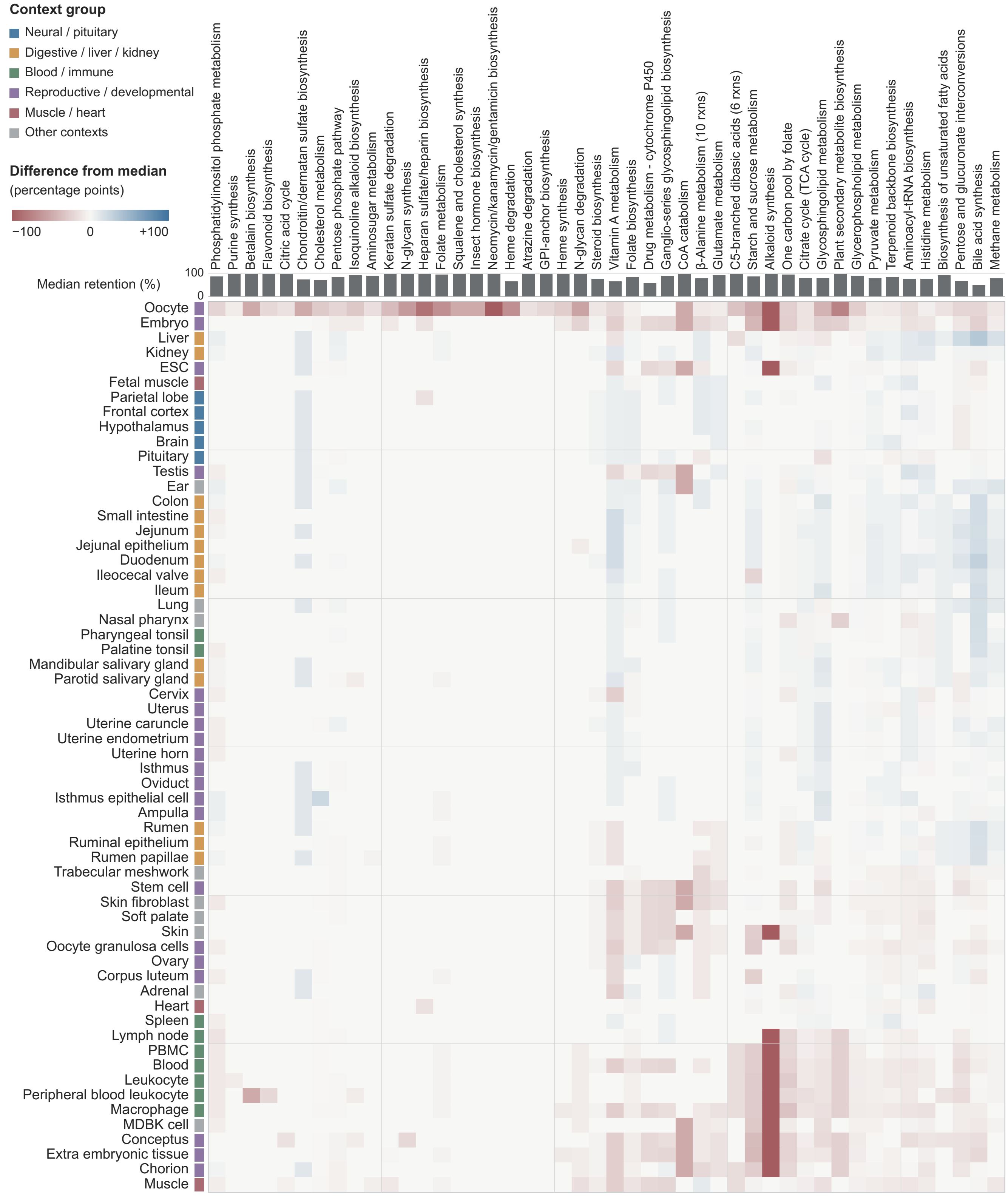



Columns 48-93 of 185. Of 161 bile-acid synthesis reactions in iCow, the liver model retains 138, the duodenum model 127 and the ileum model 113. Bars show median retention across 60 models. Cells show the percentage of distinct parent subsystem reactions retained, minus that median. White marks the median. Rows follow the gene-content order and group colours of Figure 6. Columns follow average-linkage clustering of standardized retention profiles (Euclidean distance). Subsystems overlap. ESC, embryonic stem cells. MDBK, Madin-Darby bovine kidney cells. PBMC, peripheral blood mononuclear cells. Supplementary Table 9 gives counts, absolute percentages and full subsystem names.

#### Supplementary Fig. 3

### Fatty-acid elongation and degradation across context models

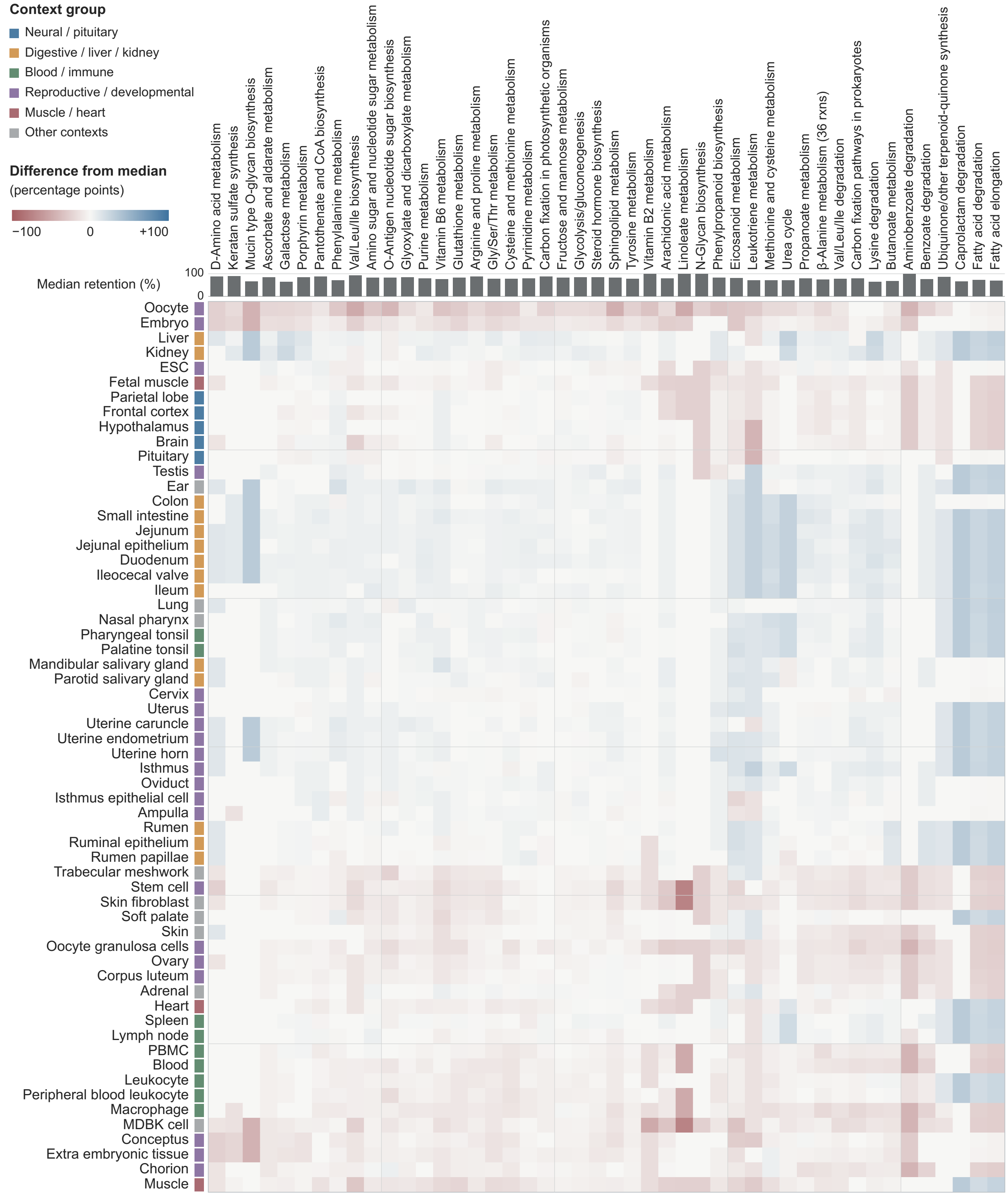



Columns 94-139 of 185. The muscle model retains 79 of 82 elongation reactions and 98 of 105 degradation reactions. The corresponding brain counts are 36 and 52. Bars show median retention across 60 models. Cells show the percentage of distinct parent subsystem reactions retained, minus that median. White marks the median. Rows follow the gene-content order and group colours of Figure 6. Columns follow average-linkage clustering of standardized retention profiles (Euclidean distance). Subsystems overlap. ESC, embryonic stem cells. MDBK, Madin-Darby bovine kidney cells. PBMC, peripheral blood mononuclear cells. Supplementary Table 9 gives counts, absolute percentages and full subsystem names.

**Supplementary Fig. 4**

### Variable and constant subsystem retention across the atlas

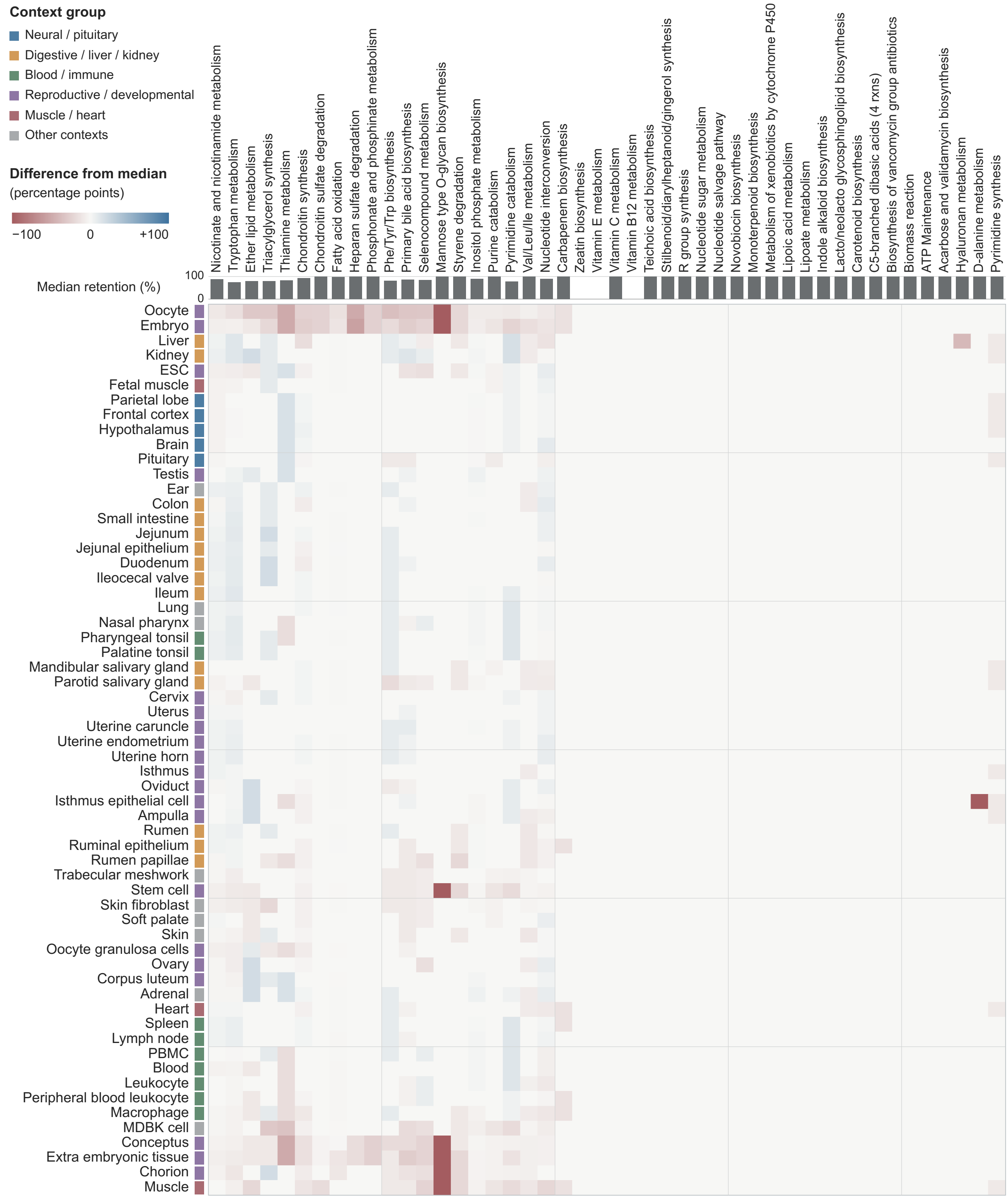



Columns 140-185 of 185. The 22 subsystems at positions 161-182 have constant retention. All models contain the ATP maintenance reaction and none contains the single reaction annotated to vitamin B12 metabolism. Bars show median retention across 60 models. Cells show the percentage of distinct parent subsystem reactions retained, minus that median. White marks the median. Rows follow the gene-content order and group colours of Figure 6. Columns follow average-linkage clustering of standardized retention profiles (Euclidean distance). Subsystems overlap. ESC, embryonic stem cells. MDBK, Madin-Darby bovine kidney cells. PBMC, peripheral blood mononuclear cells. Supplementary Table 9 gives counts, absolute percentages and full subsystem names.

##### Supplementary Tables 1-9

### Supporting workbooks

Each workbook opens with a guide to its worksheets and sources.

| Table and contents | Excel workbook |
| --- | --- |
| **Supplementary Table 1. Reconstruction inventories and annotations**<br>Checkpoint inventories, original subsystem labels, harmonized families, compartment counts and the stage-matched Brown Swiss comparison. | Supplementary_Table_1.xlsx |
| **Supplementary Table 2. Reconstruction medium and diagnostic conditions**<br>The 44 medium components and their exchange bounds, together with inputs, targets and constraints for three diagnostic tasks. | Supplementary_Table_2.xlsx |
| **Supplementary Table 3. Reaction-level curation records**<br>Imbalance candidates, reactions in the saved oxygen diagnostic solution, biomass precursor tests and the reaction changes made during functional curation. | Supplementary_Table_3.xlsx |
| **Supplementary Table 4. Generic-model task and quality benchmarks**<br>Essential and CellFie task definitions, safeguards, MEMOTE score provenance and reaction-level gene associations. | Supplementary_Table_4.xlsx |
| **Supplementary Table 5. Reduced bovine and human metabolic networks**<br>Membership, reaction equations, bounds and pathway assignments in the 719-reaction bovine and 903-reaction human reductions. | Supplementary_Table_5.xlsx |
| **Supplementary Table 6. Atlas inputs and model release**<br>RNA-seq library accessions, expression criteria, gene identifier mappings, candidate contexts and accepted MAT and SBML model files. | Supplementary_Table_6.xlsx |
| **Supplementary Table 7. Atlas task definitions, media and outcomes**<br>The 56 atlas task definitions and their references, the assigned media, context applicability and the recorded task outcomes. | Supplementary_Table_7.xlsx |
| **Supplementary Table 8. CPLEX rescue and numerical checks**<br>Reaction additions, solver status and numerical checks for task rescue, with a separate comparison of CPLEX tolerance settings in liver. | Supplementary_Table_8.xlsx |
| **Supplementary Table 9. Gene membership and pathway retention across the atlas**<br>Prevalence of all 2,655 parent gene entries, counts and percentages for 11,100 context-subsystem pairs, and their display order. | Supplementary_Table_9.xlsx |
